# The molecular underpinnings of a novel phagocyte in the nudibranch *Berghia stephanieae* (Á. Valdés, 2005)

**DOI:** 10.64898/2026.12.18.774921

**Authors:** Rebecca N. Lopez-Anido, Luiza de Oliveira Saad, Chloe McGibbon, Teresa Attenborough, Kate A. Rawlinson, Peter W. Reddien, Jessica A. Goodheart

## Abstract

Cellular diversification drives the diversity of life, yet we are only beginning to understand how new cell types arise. Cnidophages are novel cells found in nudibranch sea slugs that steal cnidarian stinging organelles (nematocysts). The ability to specifically engulf nematocysts suggests that cnidophages are modified phagocytes (cells specialized for phagocytosis). However, little is known about how cnidophages carry out their novel function or their transcriptomic similarity to other more conserved phagocytes, such as digestive cells and circulating immune cells. Using single-cell RNA sequencing and spatial transcriptomics in the nudibranch *Berghia stephanieae*, we reveal the transcriptome of cnidophages and show that they are most similar to a subpopulation of digestive phagocytes. Cnidophages significantly overexpressed two pattern recognition receptors (*Mrc1* and *vWFC*) and multiple solute transporters that are likely used to identify and maintain nematocysts. We also found that digestive phagocytes, including ones most similar to cnidophages, express numerous genes related to innate immunity, suggesting an immune function beyond digestion. Lastly, we identified proliferating cell populations that may give rise to both cnidophages and digestive phagocytes. These results demonstrate how phagocyte diversification can lead to the evolution of novel biology and expands our knowledge of how cells acquire new functions.

## Introduction

Innate immunity across multicellular animals relies on “professional” phagocytes: cells with a primary role in performing phagocytosis (the engulfment of cells, subcellular structures, or large particles) (1,2). Phagocytes include specialized immune cells and digestive cells, which are responsible for both innate immunity and digestion (3–9).

However, phagocytes have evolved abilities beyond these essential functions. Diversification of phagocytes has facilitated the evolution of many novel features, including biomineralization (10–12), various endosymbioses (13–20), and even adaptive immunity (21,22). Numerous novel or lineage-specific phenotypes can be traced back to a phagocyte embracing a new function. For example, in cnidarians, such as corals and sea anemones, digestive gastrodermal cells have repeatedly evolved the ability to selectively phagocytose and maintain symbiotic algal cells (15,20), allowing certain cnidarians to derive energy from photosynthesis. By repurposing existing phagocytosis pathways, phagocytes can evolve new functions and in some cases this could be associated with the emergence of a new cell type. Despite the importance of phagocyte diversification, we still know little about how new phagocytes arise and perform novel functions.

Cnidophages in nudibranch gastropods provide an excellent system for studying phagocyte diversification and novelty. Cnidophages are cells unlike any other – they are specialized to steal venom-infused organelles (nematocysts) from their cnidarian prey. Cnidophages are only found in some lineages of the shell-less nudibranch gastropods (Figure 1A), and the evolution of cnidophages has fueled a novel defense mechanism called nematocyst sequestration, in which these animals use stolen nematocysts for protection against predators. During nematocyst sequestration, nematocysts pass undigested through the branched digestive gland of the nudibranch and enter into a special organ (the cnidosac), where they are identified and engulfed by cnidophages (23,24) (Figure 1B, 1C). It has been hypothesized that cnidophages target immature nematocysts and facilitate their maturation within this specialized organelle via acidification (25,26). Nematocyst-containing cnidophages are then released from the cnidosac in response to external stimuli (e.g., predation), and stolen nematocysts are discharged when the cnidophage membrane ruptures (25). The localization of cnidophages to the end of the digestive gland, as well as their essential phagocytic function raises the possibility that cnidophages are modified digestive phagocytes that, similar to the gastrodermal cells of cnidarians, have evolved to store rather than digest. However, our limited understanding of both cnidophages and digestive phagocytes up to this point obscures how these organelle-stealing phagocytes evolved.

**Figure 1.**
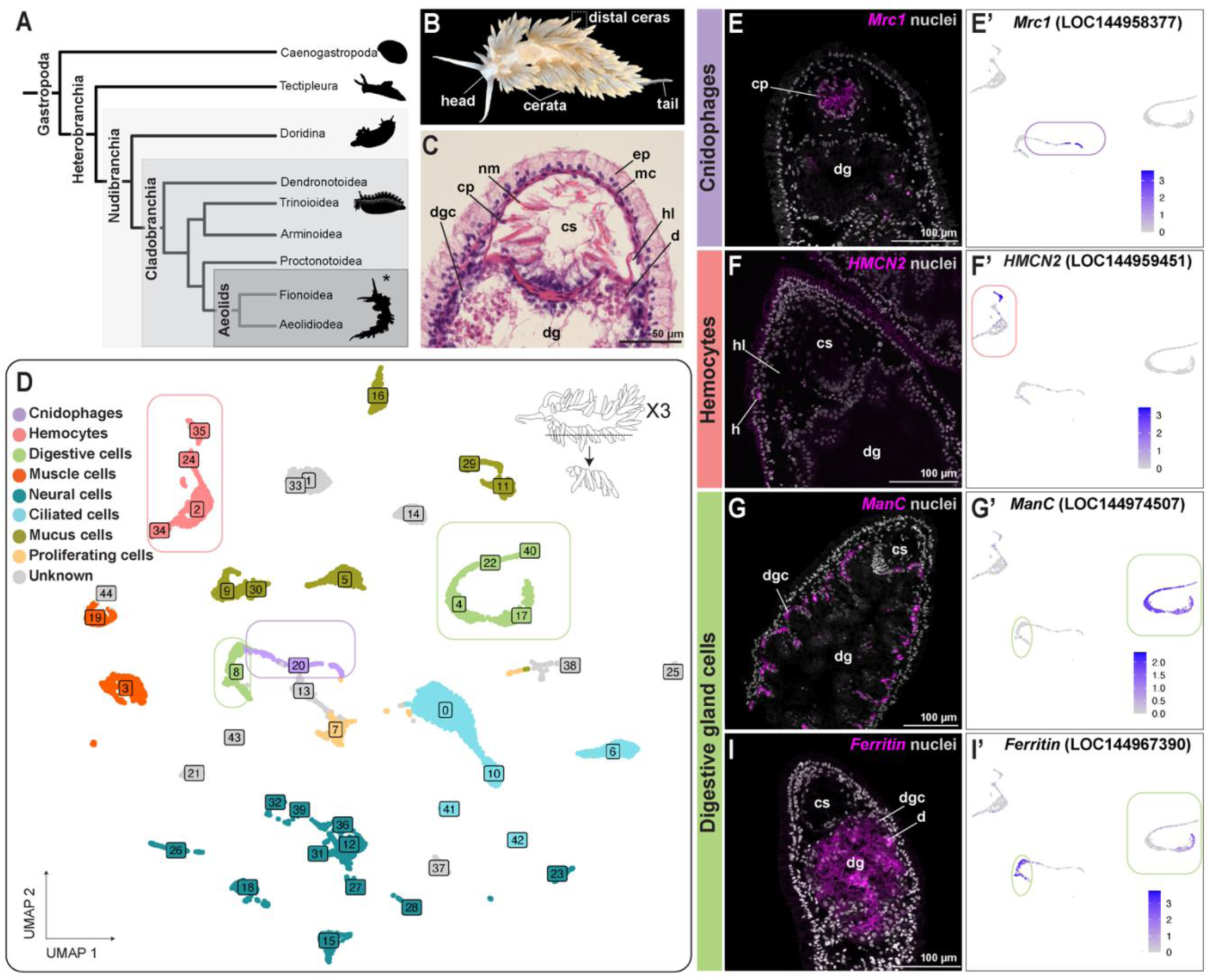
Rich cellular diversity present in distal cerata of *B. stephanieae*. **A** Phylogeny showing position of aeolid nudibranchs within Gastropoda. **B** Image of an adult *B. stephanieae* with major morphological features highlighted. **C** Hematoxylin and eosin-stained paraffin section of a ceras (single cerata) from an adult *B. stephanieae* imaged with a 63x oil objective. **D** UMAP projection of the distal cerata single-cell atlas composed of cells pooled from three adult individuals. **E - I** Hybridization chain reaction fluorescent *in situ* hybridization (HCR-FISH) detected mRNA expression (magenta) of select cnidophage, hemocyte, and digestive cell markers with nuclei in gray. **E** *Mrc1* (LOC144958377) expression in the distal ceras and **E’** in the phagocyte clusters. **F** *HMCN2* (LOC144956125) expression in the distal ceras and **F’** in the phagocyte clusters. **G** *ManC* (LOC144974507) expression in the distal ceras and **G’** in the phagocyte clusters. **I** *Ferritin* (LOC144967390) expression in the distal ceras and **I’** in the phagocyte clusters. Abbreviations: cs, cnidosac; dg, digestive gland; hl, hemolymph; d, dinoflagellate; dgc, digestive gland cell; h, hemocyte; cp, cnidophage; nm, nematocyst; mc, muscle cell; ep, epithelial cell. Dinoflagellates are autofluorescent and present in negative controls (see Supplementary Figure 1). Silhouette images in A are from PhyloPic (www.phylopic.org).

From work in other systems, we know that cells can evolve through the acquisition of novel effector genes, as evidenced by cnidarian minicollagens and cnidocytes (27,28), or through the repurposing of conserved ones (29). For example, we previously found that cnidophages in the model nudibranch *Berghia stephanieae* express macrophage mannose receptor 1-like (*Mrc1*)(30), a highly conserved pattern recognition receptor (PRR) in the c-type lectin receptor superfamily. PRRs are incredibly diverse proteins that can bind to specific microbe-associated molecular patterns (MAMPs) and/or pathogen-associated molecular patterns (PAMPs) (31,32). Since the discovery of the first PRRs in *Drosophila* embryos (33), PRRs have been shown to drive immune specificity across diverse invertebrate lineages and facilitate novel interactions, like those between host cells and intracellular symbionts (14,17,34–40). Thus, we hypothesize that cnidophage evolution may have been driven by the repurposing of the *Mrc1* PRR for nematocyst identification. Yet, we still do not know what other genes, novel or conserved, are important for cnidophage identity, function, and evolution.

In this study, we uncover the transcriptomic identity of cnidophages and compare the transcriptomes of cnidophages to different phagocytes in the nudibranch *Berghia stephanieae*, including hemocytes (i.e., immune cells) and digestive cells (Figure 1B).

We found that cnidophages are a distinct cell type with a unique transcriptomic identity and are most similar to a specific type of digestive phagocytes. Our results revealed a potential mechanism by which cnidophages may identify and maintain nematocysts through co-option of various PRRs and solute transporters. We also show that digestive cells are important phagocytes for self-versus non-self recognition, and may act as sources of cellular diversification. Cnidophages are an excellent model to examine how the diversification of phagocytes and conserved components of innate immunity drive the evolution of novelty at higher levels of biological organization.

## Results

### A rich cellular diversity is present in the distal cerata of *Berghia stephanieae*

Cerata are elongated dorsal projections that house the branched digestive gland of nudibranchs in the suborder Cladobranchia (Figure 1A, 1B) (41,42). In most nematocyst sequestering nudibranchs, like *B. stephanieae*, the distal ends of cerata also contain the cnidosac, where cnidophages identify and store nematocysts (Figure 1C) (23,41). To enrich for cnidophages and other cell types present in the distal cerata (e.g., digestive gland cells, hemocytes, and proliferating cell populations), we created a single-cell atlas of pooled distal cerata collected from three adult individuals of *B. stephanieae*. We generated transcriptomes for 9,485 cells across 45 distinct cell clusters (Figure 1D), which included the major cell types that we expected based on morphological observations (Figure 1C). Using previously published or HCR-FISH-validated cell type markers (including ones validated in this study), we categorized cell clusters into general cell types: cnidophages, mucus cells, ciliated cells, neural cells, digestive gland cells, muscle cells, hemocytes, and proliferating cells (Figure 1C, and Supplementary Data 1). However, we focused the majority of our scRNA-seq analysis on the cnidophage, digestive gland cell, and hemocyte clusters, given their known phagocytic activity in gastropods and other marine invertebrates (Figure 1D, 1E) (3,23,25,43,44).

We identified a cnidophage cluster (cluster 20) (Figure 1D, 1E) based on the cluster-specific expression of two previously identified cnidophage markers: *Mrc1 (macrophage mannose receptor 1-like* [LOC144958377]) and *Cola8a1* (*collagen alpha-1(VIII) chain* [LOC144975168]) (30,45) (Figure 1D, E, Supplementary Data 1). We found multiple hemocyte populations (clusters 2, 24, 34, and 35) based on the high expression of two conserved blood cell-related transcription factors: *Fli1* (*friend leukaemia integration 1* [LOC144977027]) and *Nkx2.5* (*NK2 Homeobox 5* [LOC144966089] (46–49) (Supplementary Data 1). We also confirmed the hemocyte specific expression of *Hmcn2* (*Hemicentin 2* [LOC144959451]) with HCR-FISH (Figure 1F). We identified clusters 4, 17, 22, 40, and 8 as representing various digestive cell populations based on the high expression of the digestive gland-specific genes: *ferritin* (*soma ferritin* [LOC144967390], previously identified in Goodheart et al. 2025) (30) and *ManC* (*mannose C* [LOC144974393]) (Figure 1H, 1I).

We further validated cell cluster identities using Visium spatial transcriptomics of both whole animal and cerata only sections (Figure 2A, 2B, Supplementary Figure 2, Supplementary Figure 3, Supplementary Figure 4). We confirmed the cnidophage-specific expression of multiple genes enriched in cluster 20 (Figure 2C), and we confirmed the digestive gland-specific expression of various genes enriched in our digestive gland cell clusters (Figure 2D). Additionally, we found expression of two muscle cell type markers, *Col4a6* (*collagen alpha-6(IV) chain* [LOC144981108]) and *Ptms* (paramyosin-like [LOC144971545]), in the foot and buccal mass of whole animal spatial sample (Figure 2E). We also detected elevated expression of the mucus cell type marker *Mucin2* [LOC144966212] in the foot tissue (Figure 2E).

**Figure 2.**
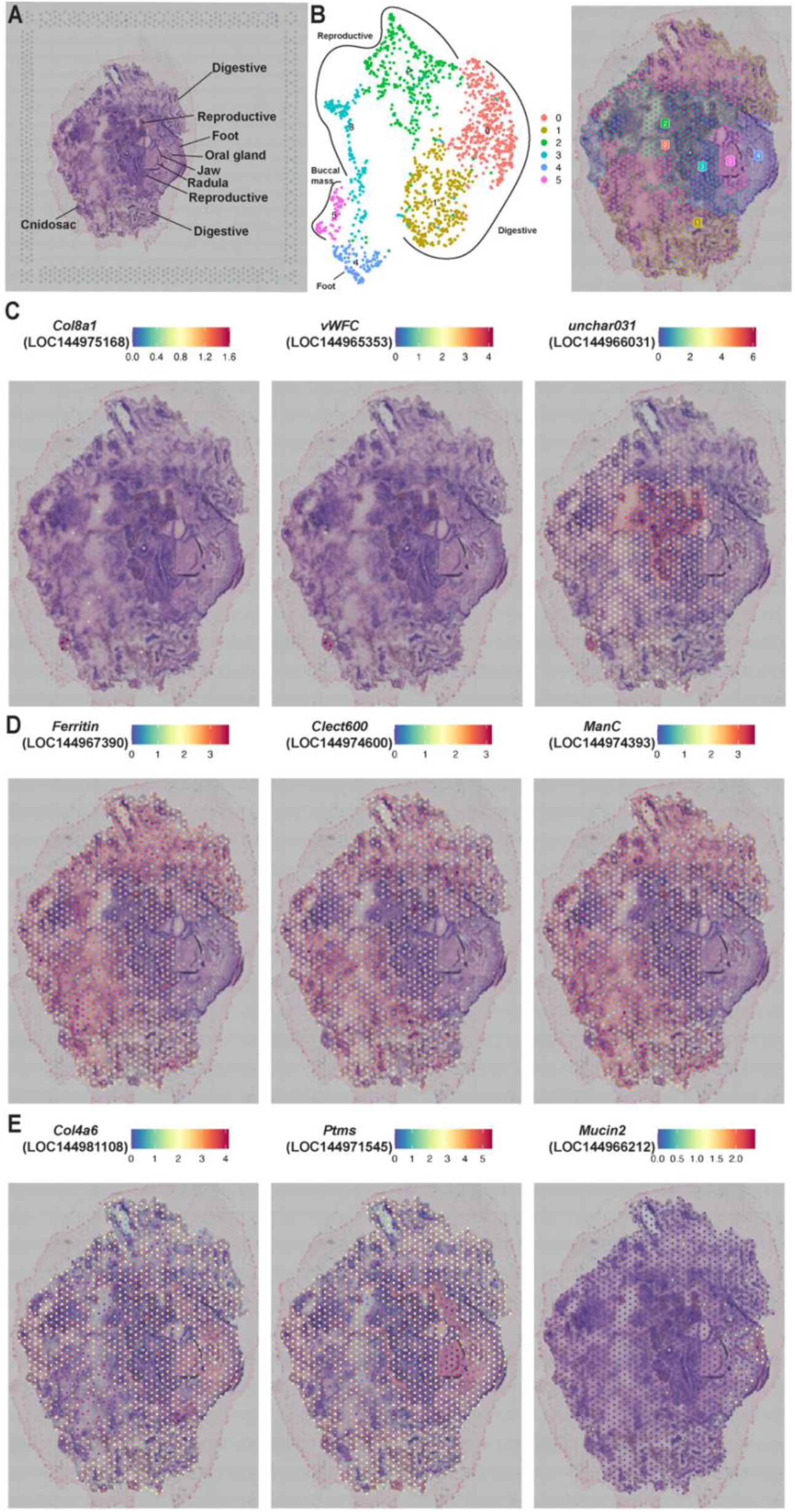
Spatial transcriptomics confirms single-cell cluster identities. **A** Representative sample of a hematoxylin and eosin-stained section of an adult *B. stephanieae* used for Visium spatial transcriptomics (sample ID is bsILN8B). Major tissue types visible in sample based on morphology are labeled. **B** UMAP projection of spots from the Visium spatial transcriptomics sample bsILN8B in **A** color code based on cluster next to color coded spots on the sample. **C** Spatial expression of select cnidophage genes that are enriched in cluster 20 of the single-cell atlas. **D** Spatial expression of select genes that are enriched in the digestive gland cell clusters of the single-cell atlas. **E** Spatial expression of two muscle cell type markers (*Col4a6* [LOC144981108] and *Ptms* [LOC144971545]) and one mucus cell type marker *Mucin2* [LOC144966212]. Spots in **C, D**, and **E** are color coded based on normalized expression level (red is high expression).

### Cnidophages rely on few PRRs, but multiple uncharacterized genes and solute transporters

To determine the transcriptional identity of cnidophages, we first examined the top 20 genes with enriched expression in this cell type, as indicated by the average log2 fold-enrichment compared to other cell types, calculated using FindMarkers in Seurat (Figure 3A, Supplementary Data 2, Supplementary Data 3). We found that the solute transporter-encoding *Slc22* (*organic cation transporter protein-like* [LOC144967447]) gene had the most enriched expression in cnidophages, with a log2 fold-enrichment in expression of 10.74 (Figure 3A, Supplementary Data 2). Within the top 20 genes with enriched expression, we also found previously identified cnidophage markers (*Cola8a1* and *Mrc1*), and eight different uncharacterized genes (LOC144965465, LOC144955851, LOC144959709, LOC144956166, LOC144959485, LOC144962581, LOC144965549, and LOC144974473). We confirmed the cnidophage-specific expression of the uncharacterized gene LOC144955852 (which we refer to as *Unchar852*) using HCR-FISH (Figure 3C). We also found another uncharacterized gene LOC144966031 (*Unchar031*) which was enriched in cnidophages (although not in the top 20), and we detected *Unchar031*+ cells in both cnidophages and developing oocytes with HCR-FISH (Figure 2C, 3C, Supplementary Figure 5). We did not detect any clear homologs in other taxa for LOC144955852 and LOC144966031 using BLAST and predicted protein domains.

**Figure 3.**
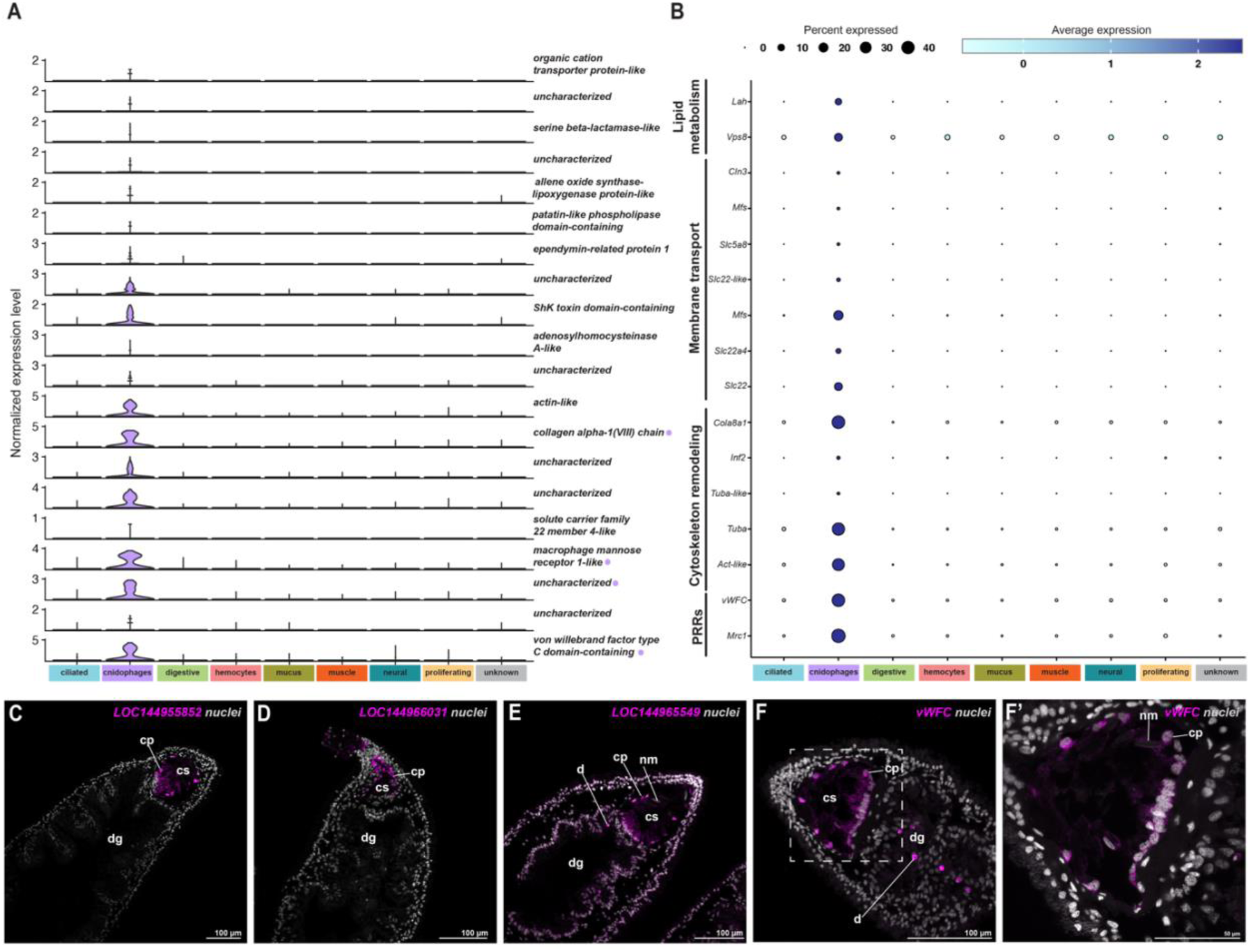
Cnidophages are enriched for uncharacterized and phagocytosis-related genes. **A** Violin plot showing normalized expression levels of the top 20 most enriched genes in cnidophages. **B** Dot plot showing the average normalized expression of phagocytosis-related genes that were enriched in cnidophages. **C - F** Hybridization chain reaction fluorescent *in situ* hybridization (HCR-FISH) detected mRNA expression (magenta) of select cnidophage markers with nuclei in gray. **C** LOC144955852 (uncharacterized gene) expression in the distal ceras. **D** LOC144966031 (uncharacterized gene) expression in the distal ceras. **E** LOC144965549 (uncharacterized gene) expression in the distal ceras. **F** *vWFC* (von Willebrand factor type C domain-containing gene [LOC144965353]) expression at 40x magnification and **F’** 100x oil magnification. Abbreviations: cs, cnidosac; dg, digestive gland; cp, cnidophage; nm, nematocyst; d, dinoflagellate. Dinoflagellates are autofluorescent and present in negative controls (see Supplementary Figure 1).

To further assess which phagocytosis-related genes might be important for cnidophage function, we examined which genes related to various components of phagocytosis are upregulated in cnidophages. We specifically focused on genes encoding proteins important for identification (e.g., PRRs), cytoskeleton remodeling to allow for engulfment and formation of phagosomes (e.g., actins and tubulins), membrane transport to facilitate phagosome maturation (e.g., solute transporters and lysosome-related genes), and lipid metabolism. The only PRR-encoding genes we found with highly enriched expression in cnidophages were *Mrc1* (LOC144958377) and *vWFC* (von Willebrand factor type C domain-containing gene [LOC144965353]). Genes with von Willebrand factor type C domains (*vWFCs)* are often associated with innate immune responses in invertebrates and are hypothesized to function as PRRs (50,51). Using HCR-FISH, we confirmed that *vWFC* expression is restricted to cnidophages and we detected *vWFC+* cnidophages throughout the cnidosac (Figure 3F). We were also able to identify *vWFC+* cells that had nematocysts (Figure 3F’). We identified five different genes associated with membrane remodeling, including multiple encoding tubulins (*Tuba* [LOC144959889], and *Tuba-like* [LOC144957300]). We identified seven different genes encoding membrane transporters that were enriched in cnidophages, including solute transporters (*Slc22* [LOC144967447], *Slc22a4* [LOC144976706], *Slc22-like* [LOC144975783], *Slc5a8* [LOC144964724], and a gene annotated as a lysosomal transporter (*Cln3* [LOC144964830]). Lastly, we identified two genes with enriched expression in cnidophages that encode proteins related to lipid metabolism and endosome recycling: *Lah-domain* (*lipid acyl hydrolase domain-containing* [*LOC144969992*]) (GO:0006629 lipid metabolic process) (52), and *Vps8* (*vacuolar protein sorting-associated protein 8 homolog* [LOC144967381])(GO:0005770 late endosome) (53,54) (Figure 3B). To determine the level of transcriptional heterogeneity in cluster 20, we ran Seurat’s FindSubCluster analysis and identified three subclusters (20_0, 20_1, and 20_2) with distinct transcriptional profiles (Supplementary Figure 6A). One subcluster (20_1) had enriched expression for our HCR-FISH validated cnidophage markers (e.g., *vWFC* and *Mrc1*). Another subcluster (20_0) had enriched expression for *Atp8a1* (*phospholipid-transporting ATPase IF-like* [LOC144956165]) and *Hnf4g* (*hepatocyte nuclear factor 4-gamma-like* [LOC144976899]) (Supplementary Figure 6B). The last subcluster (20_2) had enriched expression for various neural-related genes including *Six6* (LOC144958106) and *Nav2* (*neuron navigator 2-like* [LOC144967492]) (Supplementary Figure 6B).

### Cnidophages are most similar to a specific population of digestive phagocytes

To better assess the possible relationship between cnidophages and other phagocytes, we used a neighbor-joining approach similar to that of Musser et al. 2021 (55). In our neighbor-joining cell tree, we recovered bootstrap support (BS) greater than 90% for major cell types present in our scRNA-seq atlas including hemocytes (BS = 100%), neural cells (BS = 100%), muscle cells (BS = 100%), mucus cells (BS = 100%), ciliated cells (BS = 100%), and digestive gland cells in clusters 4, 17, 22, and 40 (BS = 100%) (Figure 4A). We recovered cnidophages as a sister group to a single cluster of digestive gland cells (cluster 8), with strong support (BS = 99%) (Figure 4A). We showed with HCR-FISH that cluster 8 cells are located in the digestive gland (Figure 1H) and hypothesized that they are a population of digestive phagocytes based on the enriched expression of numerous genes encoding phagocytosis-related proteins in these cells, including complement receptors, transporters (e.g., ATPase-transporter and solute transporters), and digestive enzymes (Supplementary Data 2). The gene with the greatest enrichment in expression in cluster 8 was *Ifi30* (*gamma-interferon-inducible lysosomal thiol reductase-like* [LOC144956691]) (Supplementary Data 2), which is likely involved in lysosomal degradation and innate immunity (56,57). We identified multiple transcription factors upregulated in cluster 8, including *engrailed* (LOC144957689) and *T-box transcription factor* (LOC144968167) (Supplementary Figure 7), and we detected elevated expression of *Nkx-2.4-like* (LOC144981008) in both cluster 8 and our cnidophage cluster (Supplementary Figure 7). In addition to resolving relationships among annotated cell clusters, this neighbor-joining tree helped clarify potential identities of unknown clusters in the scRNA-seq dataset. For example, cluster 13 was recovered as sister to the proliferating cell cluster 7 with 98% BS, which suggests that cluster 13 may also contain proliferating cells. To assess the robustness of the relationships recovered in our tree, we generated another neighbor-joining tree based on centroid distances, similar to Bump et al. 2026 (58). This second tree also recovered cnidophages as a sister group to cluster 8 digestive cells (Supplementary Figure 8).

**Figure 4.**
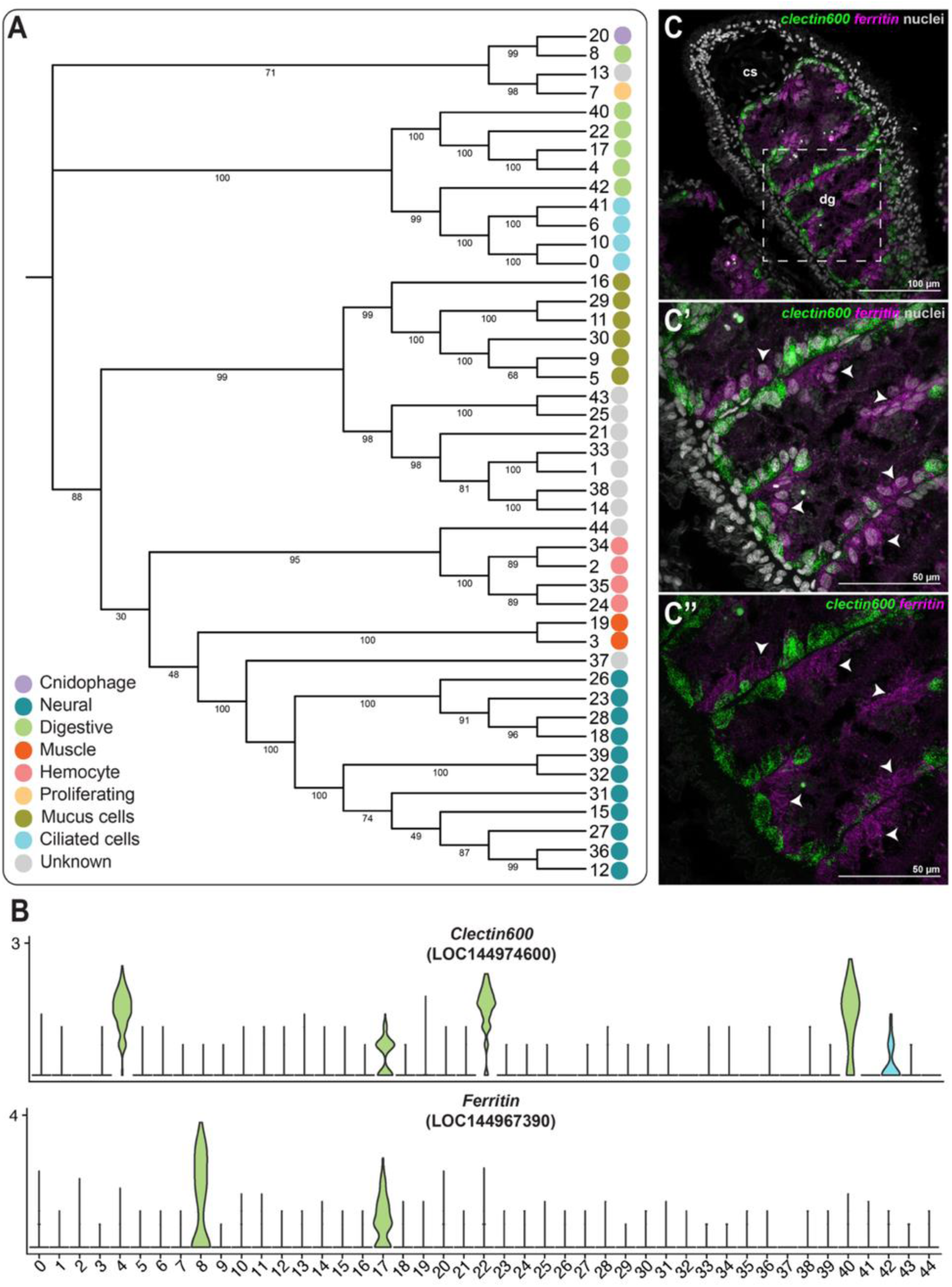
Cnidophages are most similar to a subpopulation of digestive phagocytes. **A** Neighbor-joining cell cluster tree using distances from top 3000 variable genes with bootstrap support. **B** Violin plots showing normalized expression of two digestive cell markers *Clectin600* (*c-type lectin* [LOC144974600]) and *ferritin* (*soma ferritin* [LOC144967390]). **C** Multiplexed Hybridization chain reaction fluorescent *in situ* hybridization (HCR-FISH) detected mRNA expression of *Clectin600* (green) and *ferritin* (magenta) with DAPI in gray in a distal ceras. **C’** Higher resolution (100x oil magnification) of *Clectin600* (green) and *ferritin* (magenta) expression in the digestive gland with DAPI and **C’’** without DAPI. White arrows point to *ferritin*+ cells that belong to cluster 8 in the single-cell atlas. Abbreviations: cs, cnidosac; dg, digestive gland.

To confirm that cluster 8 cells are a distinct population of digestive gland cells, we conducted a double HCR-FISH experiment with probes to *clectin600* (*c-type lectin* [LOC144974600]), which has elevated expression in clusters 4, 17, 22, 40, and 42, and *ferritin* (LOC144967390), which has elevated expression in clusters 8 and 17 (Figure 4B). We found numerous cells in the digestive gland that were *ferritin*+ and *clectin600-*, which represent the cluster 8 digestive phagocytes (Figure 4C). We also confirmed the presence of at least three different digestive gland populations: *clectin600*+ cells, *ferritin*+ cells, and *clectin600*+/*ferritin*+ cells. Notably, there were few *clectin600*+/*ferritin*+ cells, which belong to cluster 17.

### Majority of C-type lectin receptors are expressed in digestive gland cells

Given that *Mrc1* (LOC144958377) was one of the only PRRs with enriched expression in cnidophages, we hypothesized that c-type lectin receptors may be important for identifying nematocysts and thus, the evolution of cnidophages. To better investigate whether c-type lectin receptors may have been co-opted for nematocyst sequestration in cnidophages, we sought to determine the diversity and expression patterns of genes encoding c-type lectin receptors in the distal cerata of *B. stephanieae*. In the differential gene expression data, we found 172 genes that encode putative c-type lectin receptors (pfam: Lectin_C) (Supplementary Data 2, Supplementary Data 4) and we found that the majority of these genes were most highly expressed in digestive cell clusters (Figure 5A). We categorized these putative c-type lectin receptors into different categories based on their predicted protein structure. We found 42 genes encoding proteins with c-type lectin domains only, 77 genes encoding proteins with a c-type lectin domain and other non-transmembrane domains, 17 genes encoding proteins with c-type lectin and transmembrane domains, and 38 genes encoding proteins with a c-type lectin, transmembrane, and other predicted domains (Figure 5A and Supplementary Data 4).

**Figure 5.**
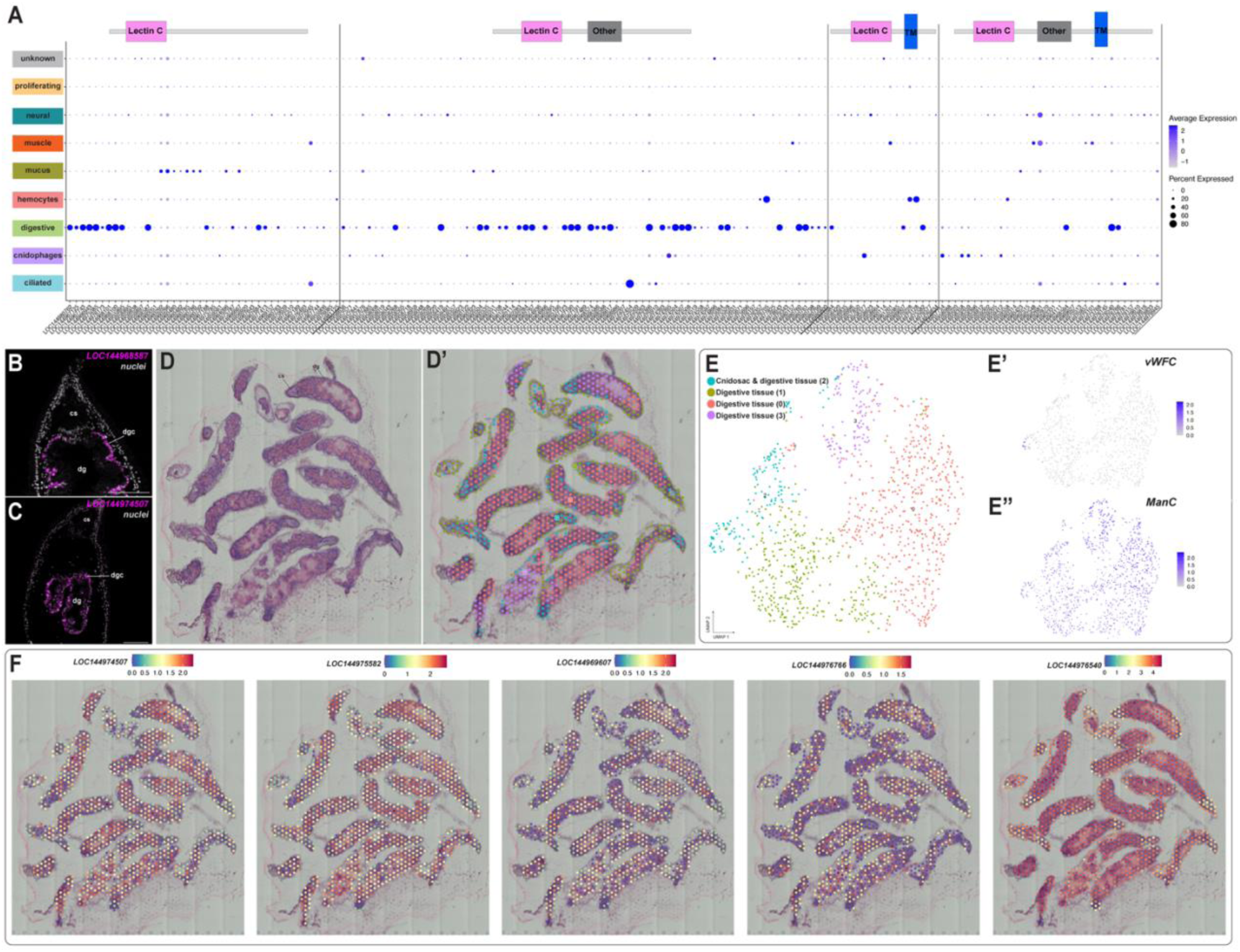
Cellular and tissue level expression of C-type lectin receptors in cerata. **A** Dot plot of expression of C-type lectin receptors differentially expressed in the distal cerata single-cell atlas. C-type lectin receptors were identified and grouped based on their predicted protein domains represented in the schematics. **B** Hybridization chain reaction fluorescent *in situ* hybridization (HCR-FISH) detected mRNA expression of *LOC144968587* (magenta) with DAPI (gray) in a distal ceras. **C**. HCR-FISH detected mRNA expression of *LOC144974507* (magenta) with DAPI (gray) in a distal ceras. **D** Hematoxylin and eosin-stained section of multiple cerata from an adult *B. stephanieae* (sample ID is bsILN10A). **D’** Spatial transcriptomics spots color code based on cluster, clusters defined in E. **E** UMAP projection of the cerata spatial transcriptomic clusters. **E’** *vWFC* (LOC144965353) expression in the cnidosac cluster in the spatial transcriptomics UMAP. **E’’** *ManC* (LOC144974507) expression in clusters representing digestive tissues in the spatial transcriptomics UMAP. **F** Spatial-transcriptomic expression of six selected c-type lectin receptors (*LOC144974507*, *LOC144969607*, *LOC144975582*, *LOC144976766*, *LOC144968594*, *LOC144976540*) in the digestive tissues of whole cerata. Abbreviations: cs, cnidosac; dg, digestive gland.

Two of these genes (LOC144957876 and LOC144974558) had isoforms that differed in encoding a predicted transmembrane domain or not; these genes were thus in two separate categories. We validated the digestive gland-specific expression of four genes encoding putative c-type lectin receptors with HCR-FISH (Figure 1G, 3C, 5B, 5C). *LOC144968587* (c-type lectin domain) had strong and localized expression in digestive gland cells of the distal cerata, validating our scRNA-seq gene expression data (Figure 5B). We also found strong expression of another gene encoding a c-type lectin receptor *LOC144974507* (c-type lectin and fibronectin type II domains) restricted to digestive gland cells in the distal cerata (Figure 5C).

We further validated the expression of additional c-type lectin receptors in the digestive gland using Visium spatial transcriptomics of whole cerata from an adult individual (Figure 4D). From our spatial transcriptomic clusters, we identified a cluster positive for the cnidophage marker *vWFC* and we found digestive cells present throughout spatial transcriptomic clusters (based on the expression of digestive cell marker *ManC*) (Figure 5E). We then selected six c-type lectin receptor genes (LOC144974507, LOC144969607, LOC144975582, LOC144976766, LOC144968594, and LOC144976540) that represented c-type lectin receptors with different predicted protein domains from Figure 5A for further spatial expression analysis (Figure 5F).

Although we found variation in the expression patterns of these six c-type lectin receptor genes, they were all expressed in digestive gland tissues, confirming the findings from scRNA-seq (Figure 5F).

### Presence of a proliferating cell population in the cnidosac of *B. stephanieae*

In our single-cell atlas, we found at least one (cluster 7) population, potentially two (cluster 13), of proliferating cells present in the distal cerata (Figure 1D). We found multiple genes associated with DNA replication enriched in cluster 7 including *mcm4-A-like* (LOC144977464), *mcm2-like* (LOC144974890), *mcm7-B-like* (LOC144980980), and *PCNA-associated factor-like* (LOC144964541) (Figure 5A) (Supplementary Data 1). To identify where these proliferating cells are located in the distal cerata, we conducted a F-ara-EdU experiment to label cells that are in S phase (actively proliferating) and all the descendants of those cells. We found F-ara-EdU+ cnidophages, and another population of F-ara-EdU+ cells in the digestive gland, right before the opening into the cnidosac (Figure 6A, 6B). In some cerata, we identified a few F-ara-EdU+ cells in the channel connecting the digestive gland to the cnidosac (Figure 6A). In other cerata, we found two separate populations of proliferating cells at the base of the cnidosac and at the distal end of the digestive gland (Figure 6B). We also found cerata with high numbers of F-ara-EdU+ cells present in the cnidosac (Figure 6C). Our finding of F-ara-EdU+ cells at the base of the cnidosac is consistent with previous findings in other aeolid nudibranch species that identified a “proliferation zone” within the cnidosac, which is hypothesized to replenish cnidophages that have been expelled during defense responses (41,59). This may suggest that the proliferating cells in our single-cell atlas give rise to mature cnidophages, replacing cnidophages that are expelled during defensive behavior.

**Figure 6.**
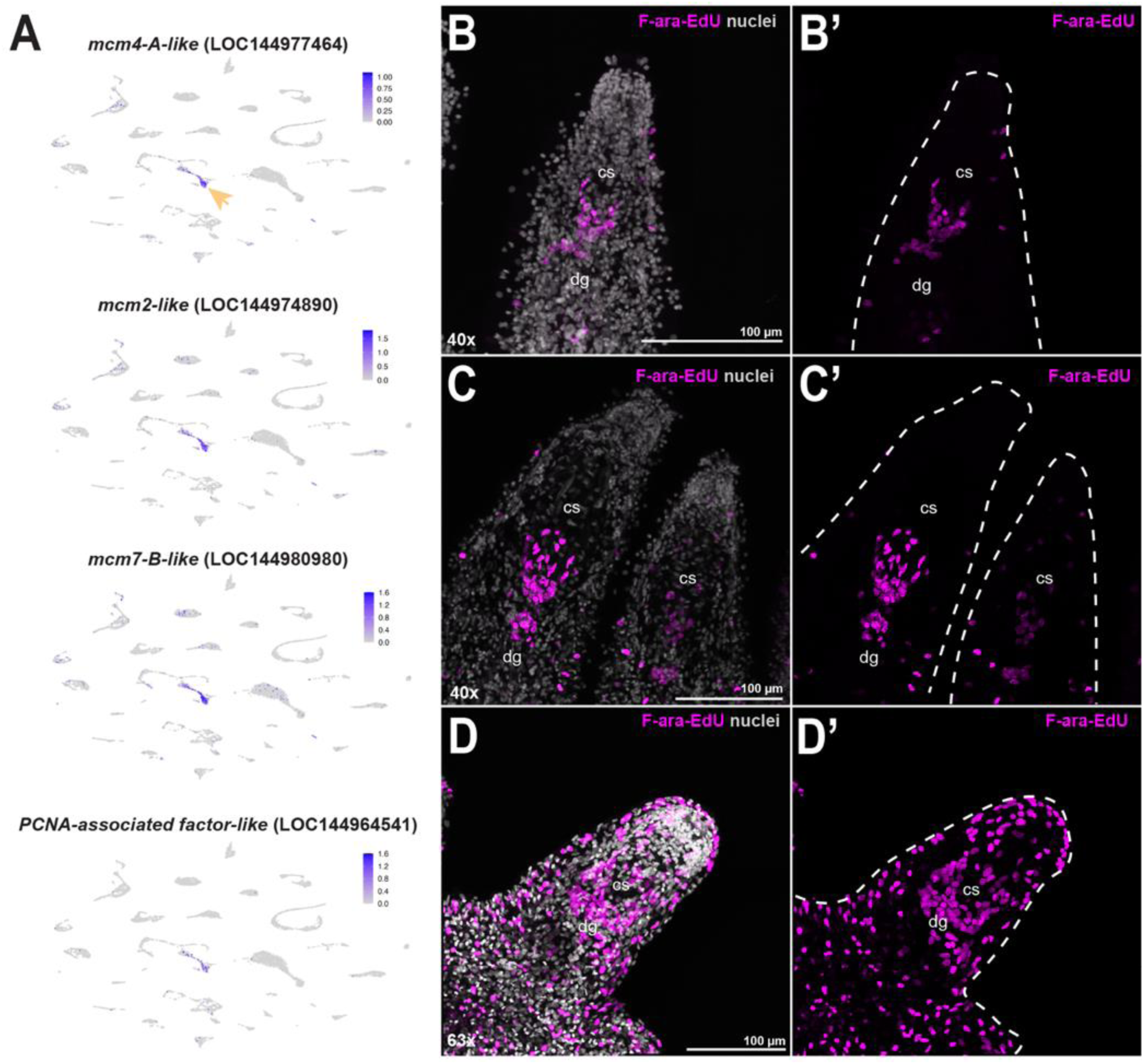
Proliferating cell population present in the distal cerata. **A** Expression of *mcm4-A-like* (LOC144977464), *mcm2-like* (LOC144974890), *mcm7-B-like* (LOC144980980), and *PCNA-associated factor-like* (LOC144964541) in the distal cerata single-cell atlas. **B - D** F-ara-EdU+ cells (magenta) in four different distal cerata with nuclei in gray. **B** F-ara-EdU+ cells in a distal ceras with a DAPI nuclei stain and **B’** without it. **C** F-ara-EdU+ cells in the distal half of two cerata with a DAPI nuclei stain and **C’** without it. **D** F-ara-EdU+ cells in another distal ceras with higher resolution (63x) with a DAPI nuclei stain and **D’** without it. Abbreviations: cs, cnidosac; dg, digestive gland.

## Discussion

Through single-cell RNA sequencing of the distal cerata, we uncovered the transcriptional identity of cnidophages, a novel phagocyte only found in some lineages of nudibranch gastropods. We show that cnidophages express numerous genes encoding proteins with known roles in phagocytosis, including two PRRs, cytoskeleton remodeling genes, and solute transporters. Our findings indicate that cnidophage evolution was driven by both gene co-option (repurposing phagocytosis genes for a new function) and acquisition of lineage-specific genes (i.e., those without clear homologs in other taxa). We also identified the putative sister cell type to cnidophages, a type of digestive phagocyte that is more similar to cnidophages than to other digestive cells.

This is consistent with the hypothesis that cnidophages are modified digestive cells. Our findings additionally reveal the importance of digestive phagocytes in innate immunity and as sources of cellular diversification. Unlike vertebrates, invertebrates only depend on innate immunity, and innate immune cell types could serve as an important source for cellular diversification and novelty.

The trait that distinguishes cnidophages from all other known cell types is their ability to target —and maintain— functioning nematocysts. Our single-cell analysis revealed multiple potential mechanisms by which cnidophages could carry out this novel function. We identified two conserved PRR genes that were expressed in cnidophages: *Mrc1* (LOC144958377) and *vWFC* (LOC144965353). The surface of nematocysts contains numerous proteins that could be targeted by PRRs, including minicollagens, glycans, and lectins (60,61). In particular, c-type lectin receptors, such as *Mrc1*, are known for their ability to bind to glycans (62–65). Single-domain von Willebrand factor Type C proteins (SVWC), like *vWFC*, are soluble PRRs and function as opsonins, tagging bacteria and pathogens for phagocytosis (39,50,66,67). Thus far, at least one c-type lectin receptor, which was identified in snake venom, has been confirmed to bind von Willebrand factor proteins and induce platelet aggregation (68). Given that SVWCS can act as opsonins and that certain c-type lectin receptors can bind to them, it is possible that cnidophages might secrete SVWCS to tag nematocysts, and then use a novel c-type lectin receptor to facilitate their phagocytosis. Future proteomic and receptor-ligand biochemical experiments are needed to test whether MRC1 and the SVWCS can bind together or whether they bind independently to glycans and/or lectins present on nematocysts.

After identifying nematocysts, cnidophages then store them within specialized vacuoles until they are needed for defense (69–71). In digestive and immune-related phagocytosis, phagocytosed material is first held within a plasma membrane derived vacuole (called the phagosome) and then degraded within an acidified phagolysosome. Phagosome maturation into a phagolysosome involves a variety of membrane transport proteins, such as solute carrier transporters and ion channels, that help acidify the vacuole and contribute to cellular sensing and signaling (72–75). It has been hypothesized that phagosome maturation is paused or delayed in cnidophages, which allows them to house undigested nematocysts (71). We identified multiple solute carrier transporters with enriched expression in cnidophages (Figure 3B), which could point to the possibility that nematocysts are housed within maturing phagosomes. Acquisition of solute transporters and other membrane transporters can be markers of phagosome maturation and acidification (76,77). These specific solute transporters may be actively modulating the local environment to facilitate nematocyst maintenance and prevent or delay digestion. Interestingly, there is evidence, although minimal, to suggest that acidification drives nematocyst maturation (78), and that cnidophages increase in pH the longer they hold onto the stolen nematocysts (26). Similarly, it was recently demonstrated that a single solute transporter protein, SLC26A11, is required for proper symbiosis in both the sea anemone *Exaiptasia diaphana* and a reef-building coral (20). In *B. stephanieae*, instead of providing an algal cell with nutrients and a local environment specialized for photosynthesis, it is possible that cnidophages independently co-opted solute transporters to promote maturation of nematocysts within specialized phagolysosomes. Our findings suggest that similar evolutionary mechanisms that lead to the repeated evolution of photosymbiosis in cnidarians, such as the co-option of PRRs and solute transporter genes, may have also led to the evolution of cnidophages and nematocyst sequestration in nudibranchs. To confirm the importance of the PRRs and solute transporters we identified, future functional studies (e.g., CRISPR-Cas9 mutagenesis) are required. However, these techniques have yet to be established in nudibranchs.

Once cnidophages have acquired functional nematocysts, they are either expelled from the cnidosac in response to predation or degrade over time (41). This requires that cnidophages be continuously replaced. Previous work has documented the presence of proliferating cells in a channel that connects the cnidosac to the digestive gland and hypothesized that these proliferating cells replace expelled cnidophages (41,59). Our results are consistent with this hypothesis, and we identified two proliferating cell clusters in the distal cerata. We propose that these proliferating cells not only give rise to cnidophages *but also* digestive gland cells, as indicated by our F-ara-EdU labeling experiments. If these proliferating cells only give rise to cnidophages and digestive gland cells, that may indicate a shared cell fate specification program between these cell types. However, the differentiation potential of the proliferating cells in the distal cerata remains unclear. Future single-cell investigations across developmental stages, including stages before and after cnidophages appear, will help determine whether or not cnidophages and digestive gland cells share a fate specification program.

Our data provides the first molecular evidence that cnidophages are modified digestive gland cells. We found that cnidophages are most similar to a specific cluster of digestive phagocytes (cluster 8), which we found expressed numerous enzymes and cellular transporters related to phagocytosis (e.g., gamma-interferon-inducible lysosomal thiol reductase-like [ LOC144956691], pantetheinase-like [LOC144970652], and MFS-type transporter SLC18B1-like [LOC144956348]) (Supplementary data 2).

With HCR-FISH, we confirmed that cluster 8 corresponds to specific cells in the digestive gland that were clearly distinct from the other digestive cells present in our data. Given that cnidophages and cluster 8 digestive phagocytes are more similar to each other than any other cell type in our data, we propose that cluster 8 is the putative sister cell type to that cnidophages (i.e., these two distinct cell types evolved from a shared ancestral cell type).

More broadly, our findings provide evidence for the repeated diversification of digestive phagocytes for novel functions. Cnidarian gastrodermal cells have repeatedly evolved the ability to maintain functioning endosymbionts through modifications to conserved phagocytosis and digestive pathways (20,79–81). The digestive cells of sacoglossan sea slugs have also repeatedly evolved the ability to store rather than digest, in this case chloroplasts instead of endosymbionts (14,82–84). Similarly, we propose that aeolid nudibranch digestive cells have diversified to give rise to a truly novel cell type that is localized within a novel organ (the cnidosac) and carries out a unique function (nematocyst sequestration).

Digestive cells may act as “hotspots” for diversification leading to novel symbiotic cells, as seen in cnidarians, or novel organelle stealing cell types. Digestive cells require inherent plasticity because of their constant interactions with the external environment (e.g., food particles and pathogens) and this plasticity may provide variation for novelties to arise (3,85). There is increasing evidence, including our findings here, that digestive cells use PRRs and contribute to innate immune function (3,5,80,86–88).

PRRs are an incredibly diverse group of immune-related proteins with numerous documented lineage-specific expansions (34–36,89–92). Gene family expansions of PRRs could lead to neofunctionalization or subfunctionalization via combinatorial receptor partitioning that would then allow digestive phagocytes to more easily gain new functions. Similarly to secretory cells, from which much work on cell type evolution is focused (55,93–97), the diversification of digestive cells may be advantageous and lead to repeated evolution of novel functions. Although vertebrates can use adaptive immunity to respond to new infections, the vast majority of animals are invertebrates that must rely largely on their innate immunity for protection (32,37,38,51,67,89,98). Innate immunity may therefore serve as an important source of both molecular diversification (e.g., PRR expansions to identify new targets) and cellular diversification (e.g., the evolution of phagocytes with functions beyond innate immunity).

In conclusion, we present the first single-cell RNA sequencing study on the identity of a truly novel phagocyte: the cnidophage. We provide an explanation for how novel phagocytes, such as cnidophages, may have evolved and we identified digestive phagocytes as potential sources of cellular diversification. Our findings suggest that cellular and molecular components of innate immunity, such as digestive cells and phagocytosis-related pathways, provide a substrate for evolutionary novelty.

## Methods

### Animal rearing and tissue collection for single-cell RNA sequencing

We collected three reproductively mature adult *B. stephanieae* from a continuous culture in the Reddien lab at the Whitehead Institute for Biomedical Research (Massachusetts Institute of Technology, Cambridge, MA). The *B. stephanieae* culture was reared following previous methods from Goodheart et al. 2022 and Goodheart et al. 2023 (23,99). The three selected adults were fed the anemone *Exaiptasia diaphana* throughout their adult life, and they were fed ∼1-3 days before the single-cell experiment. To enrich cell suspensions for cnidophages, which are relatively rare cell types, we dissected the distal half of cerata from the three individuals for the single-cell dissociation and sequencing. In total, we collected ∼80 distal cerata.

### Single-cell dissociation

We used a razor blade to finely cut up distal cerata tissues, and then incubated the sample in an enzymatic solution of 0.1% liberase TL (Millipore Sigma Catalog No. 5401020001), 2% pronase (ThermoScientific Catalog No. 50-100-3275), and 50 mg/ml DNAse (Millipore Sigma Catalog No. 50-100-3275) in calcium magnesium free sea water (450mM NaCl, 9mM KCl, 30mM Na2SO4, 2.5mM NaHCO3, 25mM HEPES, 10mM Tris-HCl, 2.5mM EDTA) at 34 °C. We gently pipetted with a p1000 wide bore (ThermoScientific Catalog No. 21-236-2C) every ∼10 minutes for ∼2 minutes until the tissues were fully dissociated (∼ 20 minutes). Following the incubation, we gently pipetted the solution through a 40-micron filter (ThermoScientific Catalog No. 50-233-5935) into a DNA LoBind tube (ThermoScientific Catalog No.13-698-791) and centrifuged the solution at 1250 x rpm for 5 minutes at 4 °C in a swinging bucket centrifuge. We discarded the supernatant, gently resuspended the cells in 1 ml of the 2 % BSA in D-mannitol solution (D-mannitol solution: 0.7M of D-mannitol in 1X Pbs, BSA: Millipore Sigma Catalog No. A7030, D-Mannitol: Millipore Sigma Catalog No. M9546, Pbs: ThermoFisher Scientific Catalog No. 70011044) and centrifuged again (1250 x rpm for 5 minutes at 4 °C in a swinging bucket centrifuge). We then discarded the supernatant and resuspended the cells in 500 ul. To reduce cell clumping, we gently pipetted the solution through another 40-micron filter (ThermoScientific Catalog No. 50-233-5935) into a new DNA LoBind tube (ThermoScientific Catalog No.13-698-791) and centrifuged again for 5 minutes. After the final centrifuge, we removed the supernatant and resuspended the cells in 50ul of the 2% bsA in D-mannitol solution. We then assessed cell viability by staining a subsample of our dissociation with trypan blue (ThermoFisher Scientific Catalog No. 15250061) and counted live versus dead cells with a hemocytometer. We achieved a single-cell suspension of approximately 800 cells per ul and a viability of ∼92%.

### Single cell 10x Genomics library preparation and sequencing

Immediately following viability assessment of our single-cell suspensions, we brought the live cells on ice to the Genome Technology Core at the Whitehead Institute (Massachusetts Institute of Technology, Cambridge, MA) for library preparation using 10X Genomics Chromium Single Cell 3’ GEM-X kit (10X Genomics, Pleasanton, CA, USA). After cell counting and quality control (QC), the Genome Technology Core loaded the cells onto the Chromium Controller and prepared libraries following the manufacturers guidelines. They assessed the quality of the libraries using Bioanalyzer (Agilent), and sequenced single-cell libraries on Element Biosciences’ AVITI instrument using 150×150 pair-ended sequencing.

### Genome annotation extension

To improve mapping to single-cell and spatial reads, we extended the UTR annotations from a previously published NCBI *B. stephanieae* Gnomon (GCF_034508935.2, UCSD_Bste_1.3) using publicly available PacBio IsoSeq long-read data(45).

Specifically, we used IsoQuant (v3.12.2)(100) with the complete Gnomon GTF as guide and IsoSeq alignments as input, using the --complete_genedb flag to preserve all gene biotypes including non-coding RNA. The IsoQuant-derived UTR boundaries were then applied onto the original Gnomon GTF: for each gene, the maximal 5’ and 3’ extents from IsoQuant were compared against the genome boundaries, and where IsoQuant evidence exceeded Gnomon, the outermost exon of each transcript was extended accordingly. Extensions were capped at 20 kb per side to prevent run-on artifacts.

Internal gene structure, including CDS, start_codon, stop_codon, and internal exon boundaries, was never modified. No novel genes or transcripts were added in this process. We also appended the mitochondrial annotation (38 genes from GenBank MW027646, reverse-complemented to match the L-strand orientation of the nuclear assembly) (101), bringing the total to 25,400 genes and 49,153 transcripts. Of the nuclear genes, 3,590 (14.2%) were extended, adding 15.8 Mb of annotated genic span.

### Single cell analysis

We made a custom reference transcriptome using the updated *B. stephanieae* genome with 10X Genomics Cell Ranger v9.0.1 (cellranger mkref) (102), and then we mapped single-cell reads to the custom reference transcriptome also with Cell Ranger v9.0.1 (cellranger count). We obtained excellent mapping results with 73.1% of the reads confidently mapped to the genome, 66.2% confidently mapped to the transcriptome, and a sequencing saturation of 62.4% (Supplementary data 6). Pre-filtering we obtained gene expression data for 16,858 cells and 24,817 genes with 35,714 mean reads per cell (Supplementary data 6). We conducted quality filtering, clustering, and dimensionality reduction in R using Seurat v5.4.0. We visualized the distribution of genes and unique molecular identifiers across cells, using R code based on a guide from the Bioinformatics & Research Computing group at the Whitehead Institute (http://barc.wi.mit.edu/education/hot_topics/scRNAseq_2021/SingleCell_Seurat_2021.html) (Supplementary Figure 9A) and from Seurat (103) (Supplementary Figure 9B), and we filtered to remove cells at the tail ends of the distribution. Specifically, we removed cells with fewer than 200 or greater than 4000 genes (nFeature) and fewer than 1000 or greater than 3000 unique molecular identifiers (nCount). We also removed cells with greater than 30% mitochondrial gene expression, and we used scDblFinder v1.20.2 (https://github.com/plger/scDblFinder) with dbr.per1k=0.004 to remove potential doublets from our dataset. After quality control filtering, we used Seurat’s SCTransform to normalize, scale, and find the top 3,000 variable features for the 9,485 cells remaining in our single-cell dataset. We selected the number of dims to use for clustering based on an ElbowPlot (Supplementary Figure 9C), and we used clustree (104) to assess cluster stability over different resolutions (Supplementary Figure 9D).

We ran Seurat’s FindNeighbors with 20 principal components (dim= 1:20) and FindClusters with a resolution of 0.8, which resulted in our final distal cerata atlas of 9,485 cells across 45 clusters.

### Characterization of single cell clusters

We identified gene markers (differentially expressed genes) for each cluster using Seurat’s FindAllMarkers and we only examined genes with a log2 fold-change of at least 1.5 and an adjusted p-value less than 0.0001. We enhanced our annotations of the gene markers using the Trinotate pipeline with eggNOG-mapper, HMMER/PFAM, and tmhmm v2 based gene annotations (https://github.com/Trinotate/Trinotate/wiki) (105–107) (Supplementary Data 2). To determine the broader cell types and classes present in our single-cell atlas, we used HCR-FISH validated *B. stephanieae* and previously identified cell type markers (Supplementary Data 1). We visualized gene expression patterns using Seurat, SCpubr, and scCustomize (103,108,109).

### Assessment of cell cluster similarities

We identified our phagocyte cell types of interest (cnidophages, digestive cells, hemocytes) as described above. To determine the similarity or closeness of the different cells clusters, we used a neighbor joining approach as described in Musser et al. 2021(109). We first acquired the top 3000 variable genes from SCTransform (var_genes <-VariableFeatures(sobj_3sct, assay = “SCT”)) and then we created average expression matrices using AggregateExpression from Seurat. We used the R package ‘ape’ to calculate distances in our variable gene matrix (method = euclidean) and to reconstruct a neighbor-joining tree based on the distance matrix (110). We performed 10,000 bootstraps replicates to assess support for each node in the tree, and we visualized the tree using the Interactive Tree of Life (iTOL) and Adobe Illustrator (Adobe Inc., California, USA) (111). To confirm the relationships recovered in our tree, we also constructed another neighbor joining tree using centroid distances (from the PC embeddings for each cluster) similar to Bump et al. 2026 (107) (Supplementary Figure 8).

### Characterization of C-type lectin receptors across digestive cells, hemocytes, and cnidophages

We first identified c-type lectin receptors by examining the predicted protein domains (acquired from Trinotate pipeline with eggNOG-mapper, HMMER/PFAM, and tmhmm v2) of genes present in our differential expressions analysis from FindAllMarkers (described previously). Specifically, we identified putative c-type lectin receptors based on the presence of (1) predicted c-type lectin domain(s) only, (2) predicted c-type lectin and transmembrane domains, (3) predicted c-type lectin, transmembrane, and other domains, or (4) predicted c-type lectin and other non-transmembrane domains. We used the presence or absence of a predicted transmembrane domain to classify c-type lectin receptors as soluble or membrane bound receptors. We then assessed how many c-type lectin receptors were enriched in digestive cells, cnidophages, and hemocytes.

We visualized the expression of these different potential c-type lectin receptors across cell types in our dataset with SCpubr (108).

### F-ara-EdU immunofluorescence labeling

To identify proliferating cell populations present in the distal cerata of *B. stephanieae*, we adapted previously published F-ara-EdU labeling protocols (112,113). First, we soaked late juvenile individuals of *B. stephanieae* for 24 hours in 1mL of artificial seawater plus 12.5uL of 200mg/mL F-ara-EdU (Vector Laboratories, CCT-1403), and then we placed animals for 5 days in artificial sea water until fixation.

Animals were anesthetized in 1:1 7%MgCl and artificial sea water for 15 minutes, then fixed with 4% paraformaldehyde (w/v) overnight. Animals were then treated with proteinase K (2ug/mL) and followed by a 4% paraformaldehyde incubation for 10 min each. After two washes of PbsTx we placed animals in a click reaction solution (78.9ul Pbs, 1ul 100mM CuSO4, 0.1ul 10mM azide-flour 647 Sigma 760765, 20ul 50mM ascorbic acid) and incubated them in the dark for 30 minutes at room temperature. After 6 washes with PbsTx washes, we stained the animals with DAPI to label nuclei prior to mounting. We imaged samples on a Leica Stellaris 5 WLL Confocal Microscope in the Reddien lab at the Whitehead Institute at MIT, images were acquired at 63x magnification. We adapted this F-ara-EdU immunofluorescence protocol from previous work (Bohr et al., 2021; Zeng et al., 2018).

### Spatial transcriptomics

For spatial gene expression profiling, we optimized the 10X Visium Spatial Gene Expression platform (10X Genomics, Pleasanton, CA) for gastropod tissues. Eight *Berghia* samples were collected in total (four whole animals and four cerata only) from the Goodheart Lab culture. To prepare for cryosectioning, we flash froze the tissues in a bath of isopentane and liquid nitrogen (as recommended by 10X Genomics). We then embedded the frozen samples in Optimal Cutting Temperature compound (OCT) and sectioned the tissues to 20 µm with a Leica CM1869 Cryostat. The cryostat chamber temperature was set to -17℃ for sectioning. Slides were stored at -80℃ overnight (or for up to 4 weeks) inside sealed Visium slide tubes.

Prior to preparation for sequencing, we fixed and stained tissues following the Methanol Fixation, H&E Staining & Imaging for Visium Spatial Protocols. Following fixation and staining, the protocol called for imaging the fiducial frames in which the tissues were placed. To do so, we used the Zeiss Axio Imager M2 with the Zeiss Axiocam 712 color at the recommended 20x magnification.

For tissue permeabilization, RNA extraction, reverse transcription, cDNA synthesis and amplification, and library preparation, we used the Full Visium Gene Expression Protocol with a tissue permeabilization time of 12 minutes for *Berghia* tissues. We determined that 12 minutes was the optimal time for *Berghia* tissues using the Visium Spatial Gene Expression Reagent Kits - Tissue Optimization User Guide.

We originally tested 3 min, 6 min, 12 min, 18 min, 24 min, and 30 min permeabilization times. For all other steps, we followed the specific instructions outlined in the provided protocol. We sent all the libraries to Novogene Corporation Inc. (Sacramento, CA) for sequencing with an Illumina NovaSeq and PE150 chemistry.

### Spatial-transcriptomics analysis

We made a custom reference transcriptome using the updated *B. stephanieae* genome with Space Ranger (spaceranger-3.0.0) (spaceranger mkref). For each of our eight spatial transcriptomic samples, we performed Visium HD Manual Alignment in the Loupe browser (version 8.0.0), and we mapped the reads with Space Ranger (spaceranger-3.0.0) to the *B. stephanieae* reference transcriptome (Supplementary data 6). We conducted initial data processing in R with Seurat (v5). We selected five samples bsILN8A, bsILN8B, bsILN8C, bsILN8D, and bsILN10A for further analysis because they contained the most cnidosac and digestive tissues, based on morphology. For each of these samples, we conducted initial quality control to remove empty spots (nFeature > 0). We normalized each sample with SCTransform, and we selected the number of dims to use for clustering based on an ElbowPlot, and we used clustree (104) to assess cluster stability over different resolutions. For bsILN10A (Figure 5D), we ran Seurat’s FindNeighbors with 10 principal components (dim= 1:10) and FindClusters with a resolution of 0.3. For bsILN8A (Figure 2A), we ran Seurat’s FindNeighbors with 20 principal components (dim= 1:20) and FindClusters with a resolution of 0.8. For bsILN8B, we ran Seurat’s FindNeighbors with 20 principal components (dim= 1:20) and FindClusters with a resolution of 0.4. For bsILN8C, we ran Seurat’s FindNeighbors with 20 principal components (dim= 1:20) and FindClusters with a resolution of 0.3. For bsILN8D, we ran Seurat’s FindNeighbors with 20 principal components (dim= 1:20) and FindClusters with a resolution of 0.5.

### Hybridization chain reaction fluorescent *in situ* hybridization (HCR-FISH)

We designed HCR-FISH probes to validate cell types and c-type lectin receptor expression using the HCR 3.0 probe maker with B1 and B2 amplifiers (ÖzpolatLab-HCR, 2021, Kuehn et al.) (Supplementary Data 5), as specified in Goodheart et al. 2025 (113). We conducted HCR-FISH on paraffin sections following the protocols from Choi et al. 2018 (114), Criswell and Gillis 2020 (115), and Goodheart et al. 2025 (115). We imaged paraffin-sectioned HCR-FISH samples on the Zeiss LSM 710 inverted confocal microscopes located at AMNH. We processed images with software ImageJ FIJI (116) and AdobePhotoshop (Adobe Inc., California, USA), and we used Adobe Illustrator (Adobe Inc., California, USA) to create figures. We had at least two experimental replicates (two different individuals) for each gene of interest and we examined expression in 2-4 cerata per individual.

## Resource availability

Raw sequencing data are available through the NCBI Sequence Read Archive (PRJNA1543309). The updated genome annotation will be available on Dryad upon acceptance for publication. R code for single-cell analysis is available on GitHub at: https://github.com/rlopez-seaslugs/Lopez-Anido_et_al_2026. All other data are available in the supplementary materials.

## Acknowledgments

We are grateful for support from the Marine Biological Laboratory’s Whitman Fellowship Program. We thank Dr. Victoria Sleight and Camilo Muñoz Schuler for their helpful discussion related to HCR-FISH and single-cell analysis. We thank Patrick Aoude for providing helpful guidance on single-cell analysis, as well as the Echeverri lab, Dr.

Andrew Gillis, Callie Hershfield, Dr. Mark Terasaki, Bailey Fallon, Dr. Carsten Wolff for their help during the spatial-transcriptomics portion of this project. We thank Dr. Troy Whitfield at the Whitehead Institute for his help improving the *B. stephanieae* genome annotations. We also thank members of the Goodheart lab for their feedback, Phoebe Fu and Kelsi Hurdle for microscopy support, and Sajesh Singh for his help using the high computing cluster at the American Museum of Natural History. Lastly, we would like to thank Dr. Heike Wägele for her help with the morphological analysis of the spatial transcriptomics data.

## Author contributions

RNLA and JAG conceived of the study; RNLA, JAG, LOS, CM, and KAR collected data; RNLA, LOS, TA, and CM performed data analyses; RLNA prepared figures and drafted the manuscript; all authors contributed to study design, participated in data interpretation, and read and approved the final manuscript.

