## Supplementary Figures for "The molecular underpinnings of a novel phagocyte in the nudibranch *Berghia stephanieae* (Á. Valdés, 2005)"

#### Supplementary Figure 1. HCR-FISH amplifier only negative controls

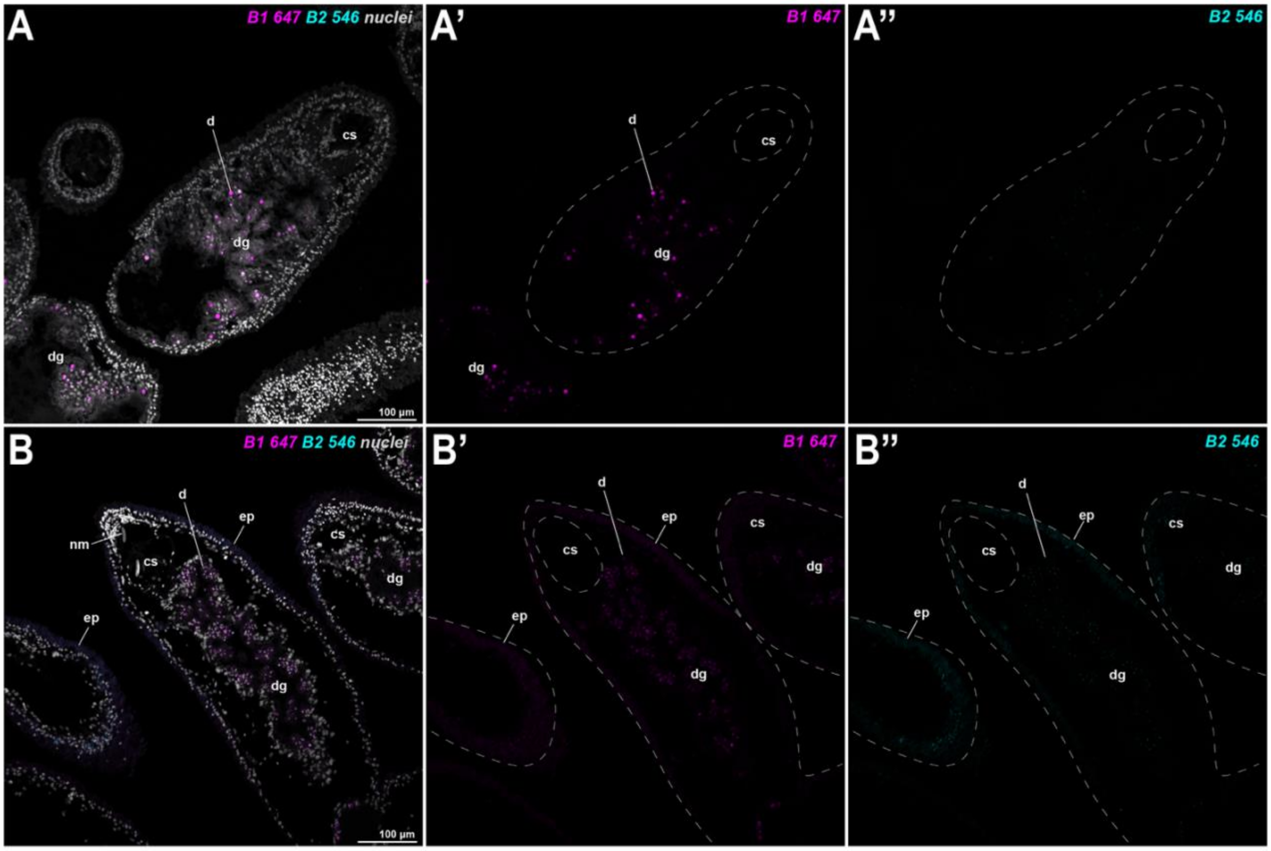



**A**-**B** HCR-FISH negative controls (amplifiers without probes) in two different individuals’ representative of low background and higher background experiments. **A** Section of a ceras with DAPI (gray), 647 amplifier (magenta), and 546 amplifier (cyan) for an individual with lower nonspecific background. **A’** 647 only channel with autofluorescent of dinoflagellates in the digestive gland. **A’’** 546 channel only with autofluorescent of dinoflagellates in the digestive gland. **B** Section of a ceras with DAPI (gray), 647 amplifier (magenta), and 546 amplifier (cyan) for an individual with higher nonspecific background. **B’** 647 only channel with autofluorescent of dinoflagellates in the digestive gland and background signal in labeled epithelial cells. **B’’** 546 channel only with autofluorescent of dinoflagellates in the digestive gland

and background signal in labeled epithelial cells. Abbreviations: cs, cnidosac; dg, digestive gland; nm, nematocyst; ep, epithelial cell; d, dinoflagellates.

#### Supplementary Figure 2. Spatial-transcriptomic analysis of sample bsILN8A

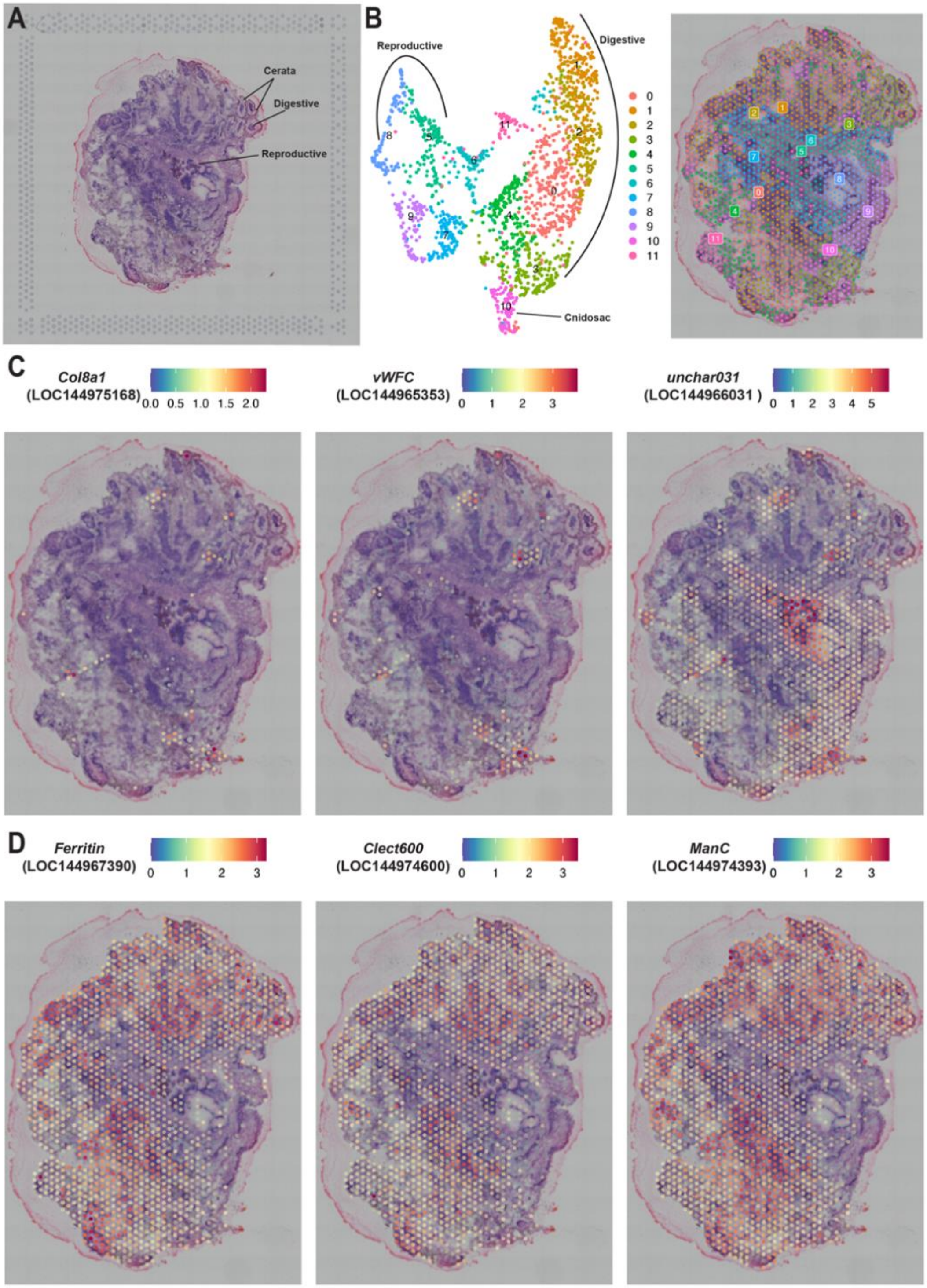

**A** Hematoxylin and eosin-stained section of an adult *B. stephanieae* used for Visium spatial transcriptomics (sample ID is bsILN8A). Major tissue types visible in sample based on morphology are labeled. **B** UMAP projection of spots from bsILN8A in **A** color code based on cluster next to color coded spots on the sample. **C** Spatial expression of select cnidophage specific genes that have been validated with HCR-FISH. **D** Spatial expression of select digestive gland genes that have been validated with HCR-FISH. Spots in **C** and **D** are color coded based on expression level (red is high expression).

#### Supplementary Figure 3. Spatial-transcriptomic analysis of sample bsILN8B

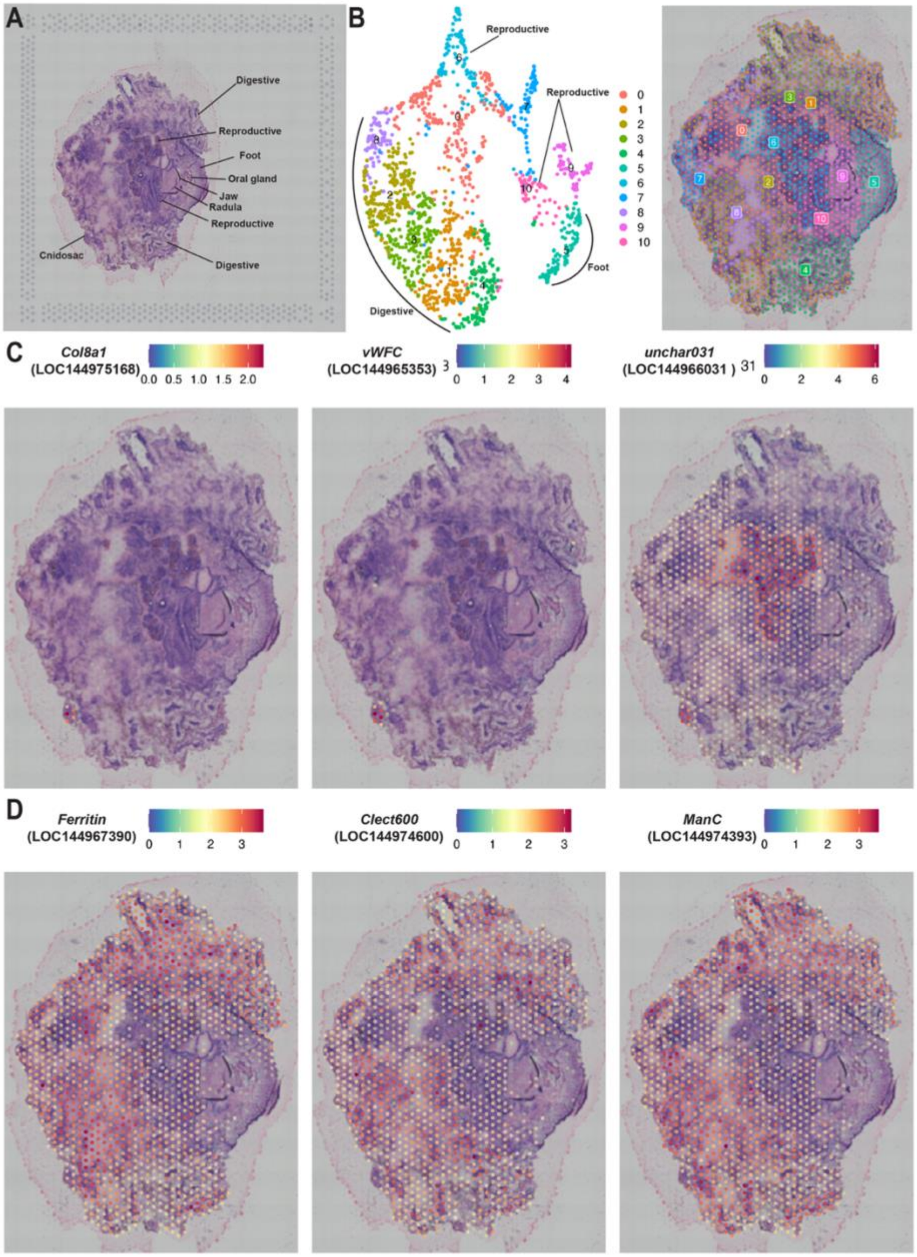



**A** Hematoxylin and eosin-stained section of an adult *B. stephanieae* used for Visium spatial transcriptomics (sample ID is bsILN8B). Major tissue types visible in sample based on morphology are labeled. **B** UMAP projection of spots from bsILN8B in **A** color code based on cluster next to color coded spots on the sample. **C** Spatial expression of select cnidophage genes that have been validated with HCR-FISH. **D** Spatial expression of select digestive gland genes that have been validated with HCR-FISH. Spots in **C** and **D** are color coded based on expression level (red is high expression).

### Supplementary Figure 4. Spatial-transcriptomic analysis of sample bsILN8D

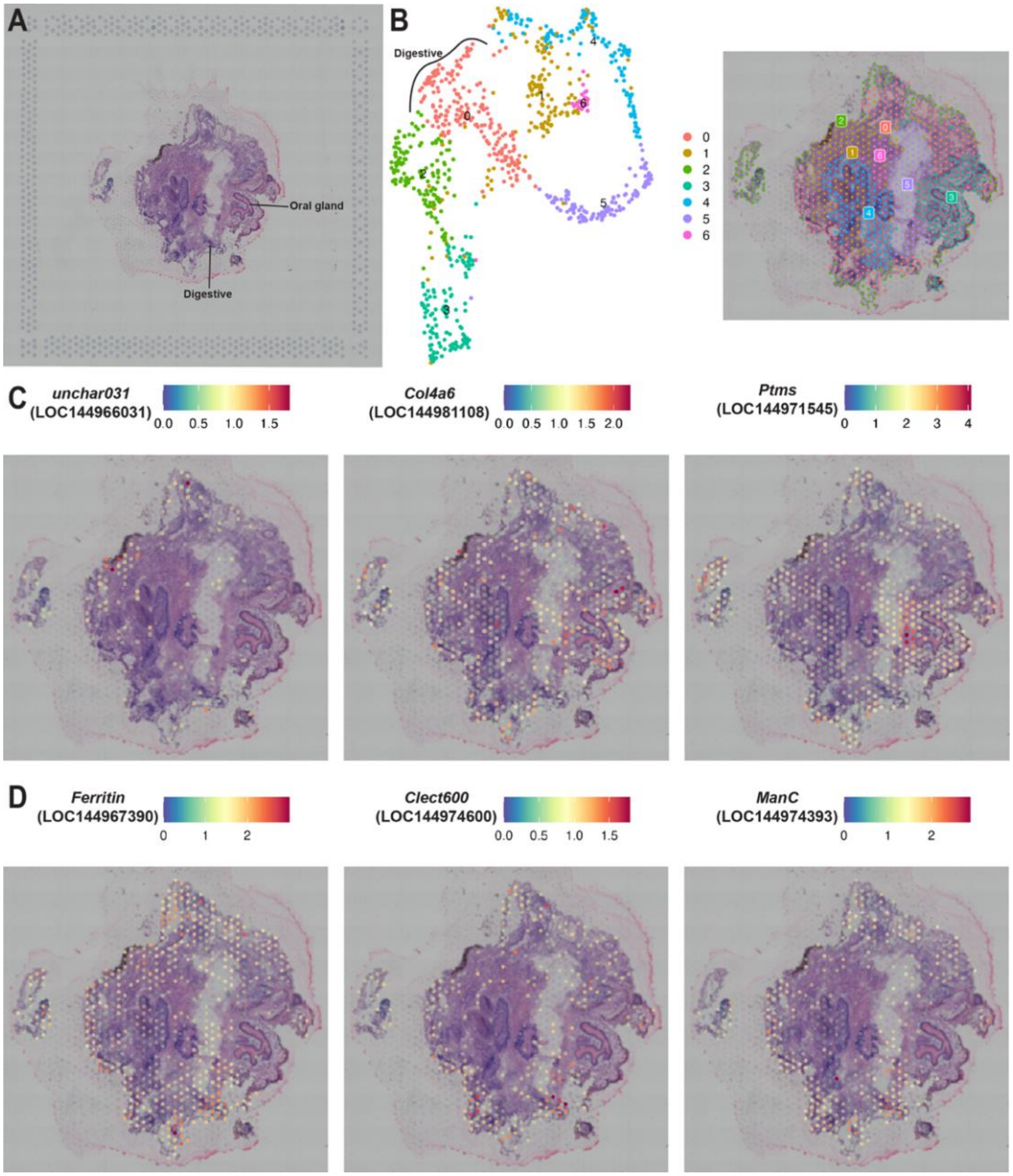


**A** Hematoxylin and eosin-stained section of an adult *B. stephanieae* used for Visium spatial transcriptomics (sample ID is bsILN8D). Major tissue types visible in sample based on morphology are labeled. **B** UMAP projection of spots from bsILN8D in **A** color code based on cluster next to color coded spots on the sample. **C** Spatial expression of select cnidophage genes that have been validated with

HCR-FISH. **D** Spatial expression of select digestive gland genes that have been validated with HCR-FISH. Spots in **C** and **D** are color coded based on expression level (red is high expression).

#### Supplementary Figure 5. *Unchar031* expressed in developing oocytes in *B. stephanieae*

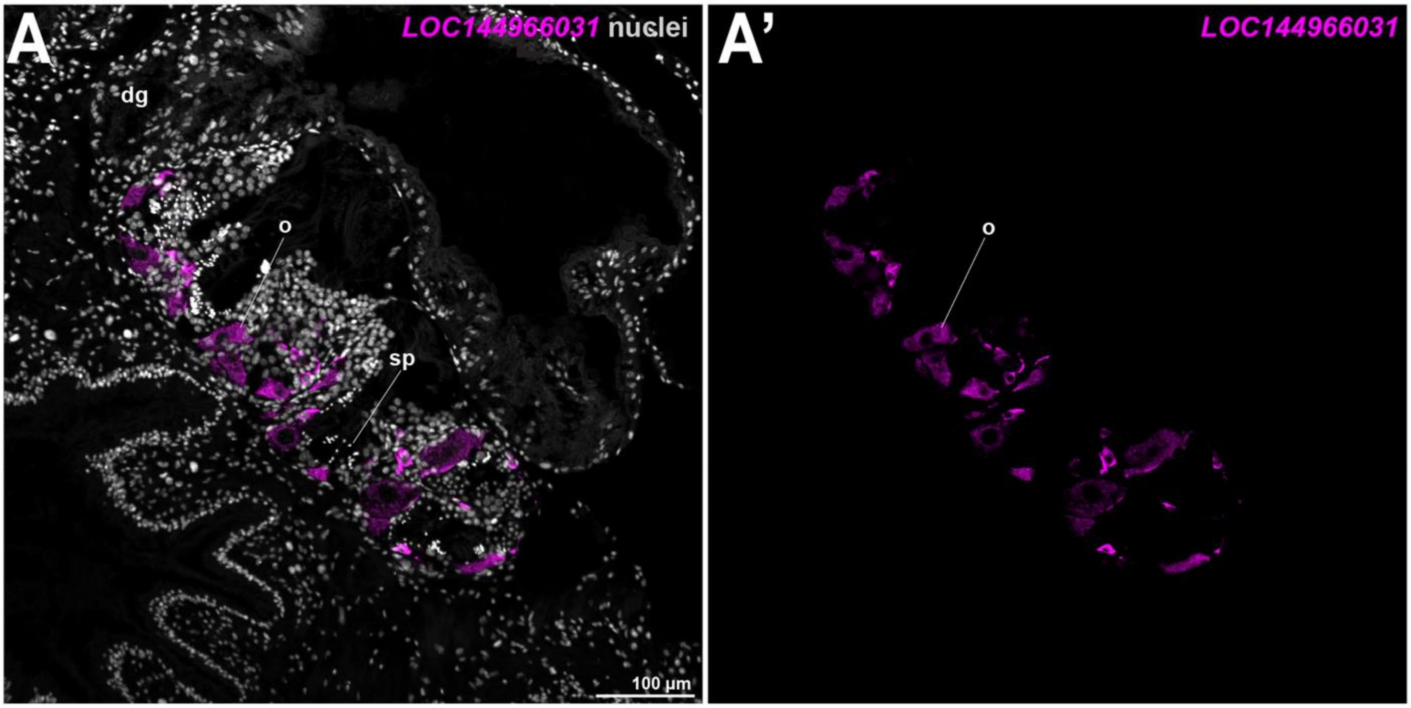



**A** HCR-FISH detected mRNA expression (magenta) of LOC144966031 (*Unchar031*) expression in developing oocytes in the reproductive system of *B. stephanieae*. **A’** LOC144966031 mRNA expression without DAPI overlay. Abbreviations: dg, digestive gland; o, developing oocyte; sp, sperm.

### Supplementary Figure 6. Cnidophage subcluster analysis

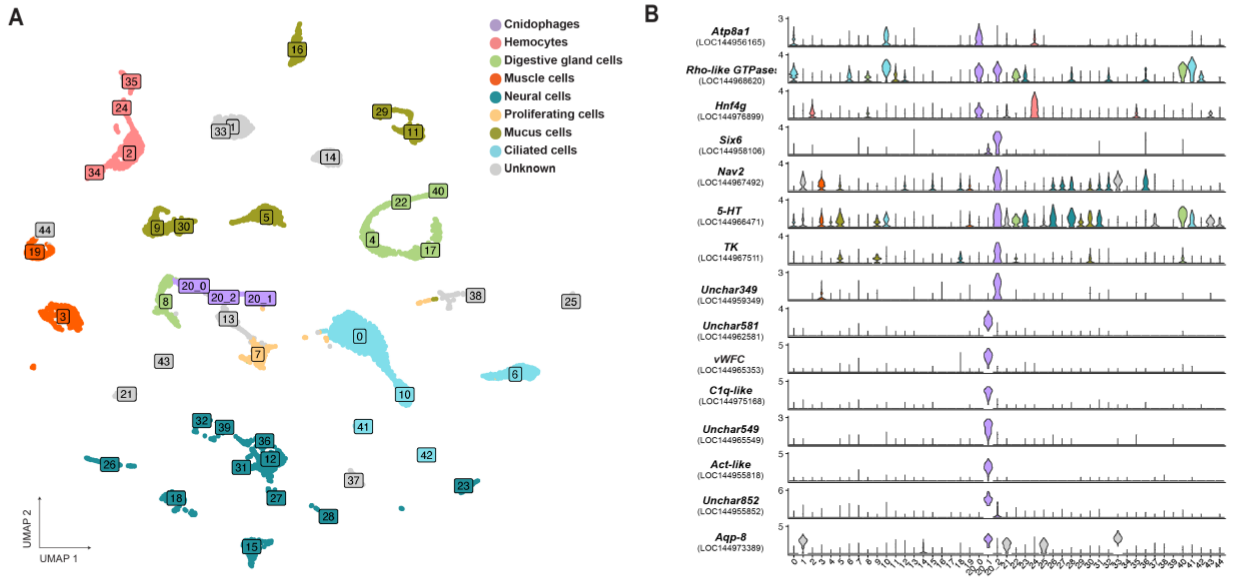


**A** UMAP projection of the distal cerata single-cell atlas with the cnidophage subclusters (22_0, 22_1, and 22_2). **B** Violin plots showing normalized expression of select genes with elevated expression in each of the cnidophage subclusters.

### Supplementary Figure 7. Transcription factors upregulated in cluster 8

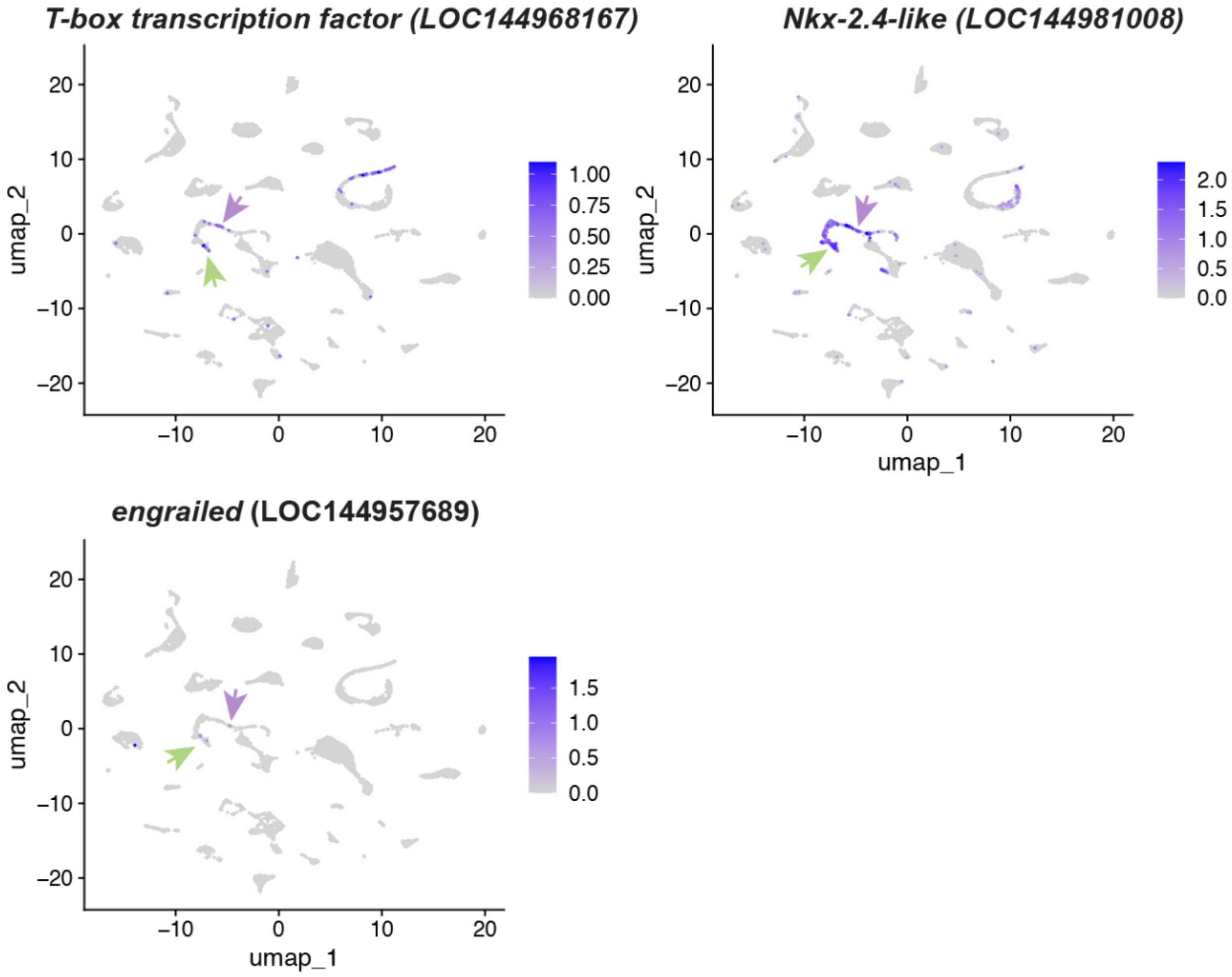


Expression patterns in the distal cerata single-cell atlas UMAP projection for select transcription factors upregulated in cluster 8 (*T-box transcription factor* [LOC144968167], *engrailed* [LOC144957689], and *Nkx-2.4-like* [LOC144981008]). Arrows highlight cells expressing these transcription factors in clusters 8 (green) and 22 (purple).

#### Supplementary Figure 8. Centroid-based cell cluster tree

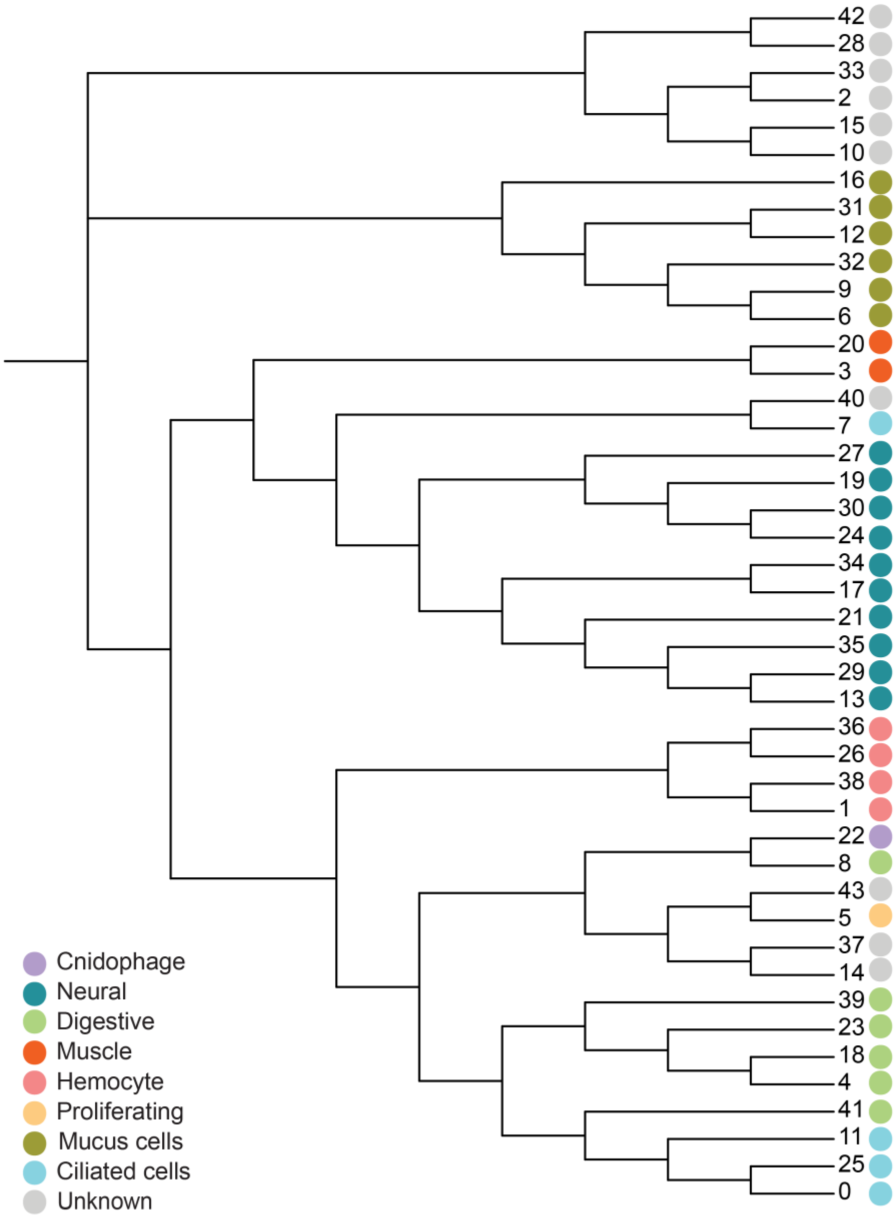


Neighbor-joining cell cluster tree based on centroid distances from the top 3000 variable genes.

#### Supplementary Figure 9. Single-cell quality control and clustering

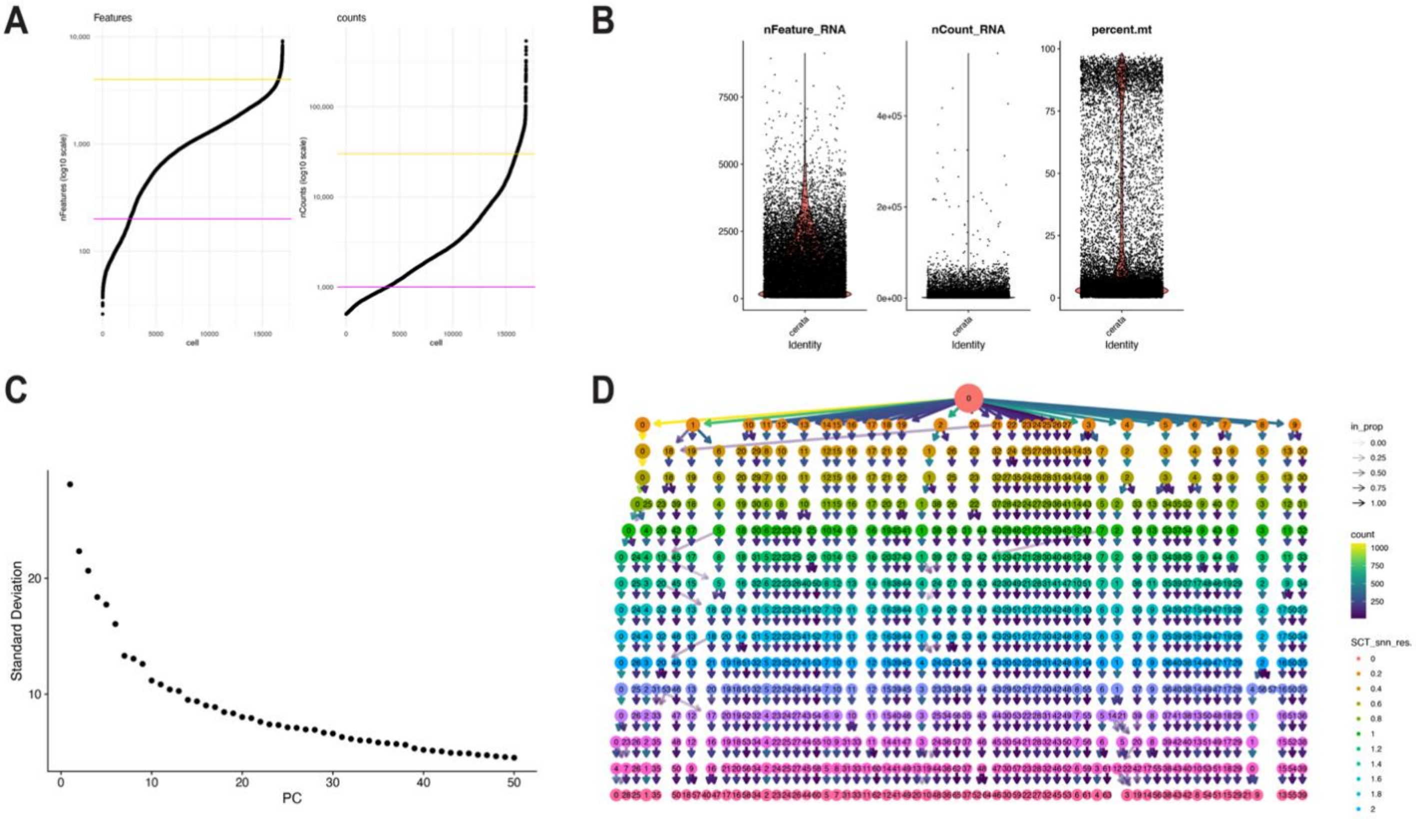



**A** Distribution of genes (features) and unique molecular identifiers (counts) across all cells (unfiltered) in the distal cerata sample (graphs made using R code from http://barc.wi.mit.edu/education/hot_topics/scRNAseq_2021/SingleCell_Seurat_2021.html). **B** Violin plots based with Seurat showing the distribution of genes (features), unique molecular identifiers (counts), and percent mitochondrial gene expression across all cells (unfiltered) in the distal cerata sample. **C** Elbow plot visualizing the standard deviation of each principal component (PC), and 20 PCs were selected based on this plot. **D** Clustering tree analysis results showing cluster stability using 1:20 dims from resolutions 0 to 2. We selected the resolution 0.8 for clustering based on the clustering tree analysis from clustertree (99).
